# An Ordinary Differential Equations Framework for Lipoprotein(a) Expression Dynamics as a Function of Copy Number Variation Length

**DOI:** 10.64898/2026.12.03.771155

**Authors:** Zachary Caterer, Ethan M. Lange, Mariaelisa Graff, Christy L. Avery, Kayla Sprenger, Christopher R. Gignoux, Maggie A. Stanislawski

**Affiliations:** Department of Biomedical Informatics, University of Colorado Anschutz, Aurora, CO, USA; Department of Chemical and Biological Engineering, University of Colorado Boulder, Boulder CO, USA; Interdisciplinary Quantitative Biology PhD Program, Biofrontiers Institute, University of Colorado Boulder, Boulder CO, USA; Department of Epidemiology, University of North Carolina Chapel Hill, Chapel Hill, NC, USA; Department of Biomedical Engineering, University of Colorado Boulder, Boulder, CO, USA

**Keywords:** Lipoprotein(a) (Lp(a)), Kringle IV-2 (KIV-2) Variable Nucleotide Tandem Repeat, *LPA* gene, Apolipoprotein(a) (apo(a)), Endoplasmic reticulum (ER) trafficking, ER-associated degradation (ERAD), Cardiovascular disease (CVD) risk

## Abstract

Lipoprotein(a) [Lp(a)] is an independent causal risk factor for atherosclerotic cardiovascular disease (CVD). A core component, apolipoprotein(a) [apo(a)], features a Kringle IV Type 2 (KIV-2) variable number tandem repeat (***n* ∈ [1, 40]**). Shorter KIV-2 isoforms are generally associated with higher plasma Lp(a) levels due to higher hepatic production, but the intracellular mechanisms of biosynthesis remain unresolved. Here, we develop a mechanistic ordinary differential equation (ODE) model of apo(a) biosynthesis linking KIV-2 repeat number to transcription, translation, endoplasmic reticulum (ER) processing, ER-associated degradation (ERAD), and secretion. Our objective was to identify which intracellular steps drive the inverse KIV-2/Lp(a) relationship and quantify their contributions across the physiological repeat range of KIV-2 (***n* ∈ [1, 40]**). The model incorporates length-dependent delays in gene expression, ER folding kinetics, and ERAD as a function of ER residence time. Parameters were initialized from published biochemical data and estimated using Bayesian inference against isoform-specific secretion data. The model recapitulates the inverse relationship between KIV-2 repeat number and circulating Lp(a), identifying ER processing and degradation as the primary rate-limiting steps. Sensitivity analyses further show that ERAD saturation produces nonlinear threshold dynamics. Importantly, while longer isoforms yield lower plasma Lp(a), the model predicts an increase in intracellular ER apo(a) burden, pointing to potential isoform-dependent hepatic stress and highlighting distinct cellular implications for RNA- and small-molecule-based Lp(a)-lowering therapies. This framework bridges *LPA* genetic variation to Lp(a) production, providing a quantitative mechanism for the intracellular determinants of Lp(a) metabolism.

## INTRODUCTION

Lipoprotein(a) [Lp(a)] is a highly atherogenic lipoprotein consisting of a Low-Density Lipoprotein (LDL)-like particle covalently bound to apolipoprotein(a) [apo(a)], encoded by the *LPA* gene ^1–4^. Elevated plasma Lp(a) is a major independent causal risk factor for atherosclerotic cardiovascular disease (CVD) and calcific aortic valve disease ^4–9^. Plasma Lp(a) concentrations vary by more than 1000-fold among the general population and are predominantly genetically determined, with the KIV-2 copy number alone explaining 40-70% of the inter-individual Lp(a) variance, though additional *LPA* variants contribute independently^10,11^.

The major genetic determinant of Lp(a) concentration is a variable number tandem repeat encoding Kringle IV Type 2 (KIV-2) domains within *LPA* ^12,13^. KIV-2 copy number varies widely between apo(a) alleles and is inversely associated with plasma Lp(a) ^14^. Shorter apo(a) isoforms generally produce substantially higher concentrations of Lp(a) than longer isoforms ^12–15^. Classic radiolabeled kinetic studies demonstrated that this relationship is driven primarily by differences in apo(a) production rather than Lp(a) catabolism, with smaller isoforms exhibiting more than twice the production rate of larger isoforms ^16,17^. Subsequent cellular studies implicated inefficient intracellular processing, including high retention and increased degradation within the endoplasmic reticulum (ER), as a contributor to the reduced secretion of larger apo(a) isoforms^18,19^.

The molecular basis of this isoform-dependent production remains difficult to quantify. Increasing KIV-2 copy number increases apo(a) protein length and therefore the number of kringle repeats that must be synthesized, folded, glycosylated, and processed before secretion. A quantitative framework that represents these processes as functions of KIV-2 copy number could therefore provide a mechanistic link between *LPA* genotype, intracellular apo(a) processing, and circulating Lp(a) concentration. Although previous cellular studies have demonstrated that larger apo(a) isoforms undergo greater intracellular retention and degradation within the endoplasmic reticulum (ER)^18,19^, the extent to which intracellular apo(a) burden varies systematically with isoform length has not been quantitatively characterized. This distinction is important because sustained accumulation of unfolded or misfolded proteins can activate ER stress pathways and, when persistent, can contribute to hepatocyte injury and liver disease^20,21^. Thus, if longer apo(a) isoforms generate greater ER burden, KIV-2 copy number could have intracellular consequences that are not captured by circulating Lp(a) measurements. This idea has therapeutic relevance because Lp(a)-lowering therapies intervene at distinct stages of the underlying biosynthetic pathways. Antisense oligonucleotides (ASOs) and small interfering RNAs (siRNAs) reduce apo(a) synthesis upstream^22–24^, whereas small-molecule inhibitors (SMIs) such as muvalaplin act downstream by preventing apo(a)-apo(b) assembly^25^. These mechanistically distinct approaches may therefore produce different intracellular consequences in individuals carrying apo(a) isoforms of different lengths. Quantifying isoform-dependent intracellular dynamics could help define these potential differences and provide a mechanistic framework for interpreting therapeutic responses.

Here, we develop a minimal, mechanistically motivated four-compartment ordinary differential equation (ODE) model of Lp(a) biosynthesis parameterized explicitly by total KIV-2 repeat number ***n*** (Figure 1). The model is intended as a tractable framework for testing whether a plausible seat of isoform-dependent intracellular processes can reproduce the observed relationship between KIV-2 repeat number and Lp(a) production, rather than as a uniquely determined representation of Lp(a) biosynthesis. The model represents transcription, translation and ER processing, and ER-associated degradation (ERAD), with isoform-dependent rate functions defined as explicit functions of repeat number. Model parameters are fixed or calibrated from published biochemical measurements where available, while poorly constrained ERAD and ER processing parameters are estimated using Bayesian inference against published isoform-specific production rate measurements^17^. Closed-form steady-state (ss) solutions and normalized sensitivity analysis are then used to quantify how each modeled process contributes to the relationship between KIV-2 repeat number and Lp(a) production. This framework provides an analytically tractable model for evaluating how isoform length influences Lp(a) production through intracellular biosynthetic processes and highlights potential intracellular consequences for emerging Lp(a)-targeting therapeutic strategies.

**Figure 1.**
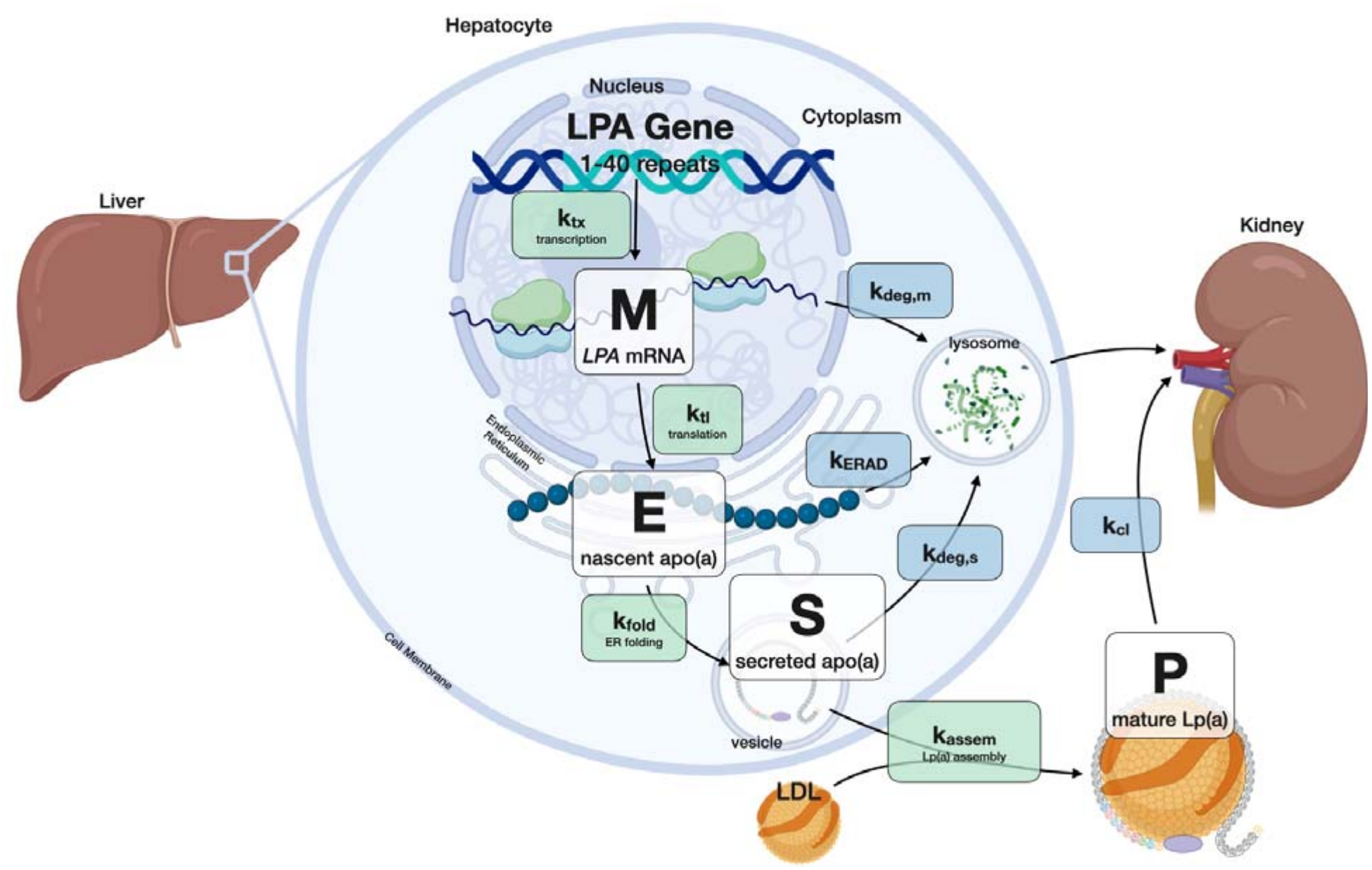
Mechanistic ODE model of intracellular apo(a) biosynthesis and assembly into Lp(a). Schematic representation of the four-compartment ODE model, detailing hepatic synthesis and systemic metabolism. Biosynthetic production steps are highlighted in green boxes, including transcription (***k*_*tx*_**), translation (***k*_*tl*_**), ER processing and folding (***k*_*fold*_**), and extracellular Lp(a) assembly (***k*_*assem*_**). Degradation and clearance pathways are highlighted in blue boxes, including mRNA decay (***k*_*deg,m*_**), ER-associated degradation (***k*_*ERAD*_**), apo(a) degradation (***k*_*deg,s*_**), and renal clearance/catabolism (***k*_*cl*_**). State variables depict *LPA* mRNA (*M*), ER-resident apo(a) (***E***), secreted apo(a) ( ***S***), and mature circulating Lp(a) (***P***).

## METHODS

### ODE Model

We developed a minimal ordinary differential equation (ODE) model of hepatic apo(a) biosynthesis and secretion parameterized by KIV-2 repeat number, ***n*** (***n* ∈ [1, 40]**). The model represents four sequential compartments modeled over time, *t: LPA* mRNA (***M***), ER-resident apo(a) (***E***), secreted apo(a) (***S***), and circulating Lp(a) (***P***).

The *LPA* mRNA compartment, (***M***), is governed by the effective transcription rate, ***k***_***tx***_(***n***) from constant DNA ***D***, and first-order mRNA degradation rate, ***k***_***deg***,***m***_.

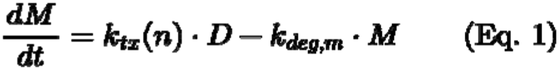

The ER-resident apo(a) compartment, (***E***), represents newly translated apo(a) prior to secretion. Apo(a) enters this compartment through translation at rate ***k***_***tl***_(***n***) and exits through ER processing at rate ***k***_***fold***_(***n***) or ER-associated degradation at rate ***k***_***ERAD***_(***n***).

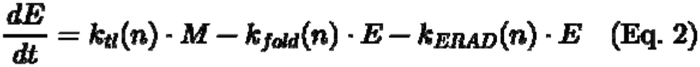

The secreted apo(a) compartment, (***S***), represents apo(a) that has successfully undergone ER processing and entered the extracellular space. Secreted apo(a) is produced through ER processing and is removed through the first-order secreted apo(a) loss rate, ***k***_***deg***,***S***_, or through apo(a)-LDL assembly at rate ***k***_***assem***_(***n***).

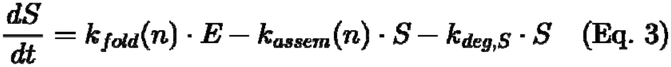

The circulating Lp(a) compartment, (*P*), represents mature Lp(a) formed through apo(a)-LDL assembly. Circulating Lp(a) is produced at rate ***k***_***assem***_(***n***) and removed through the plasma clearance rate, ***k***_***cl***_.

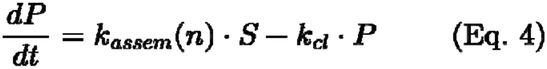

The isoform-dependent rate functions ***k***_***tx***_(***n***), ***k***_***tl***_(***n***), ***k***_***fold***_(***n***), ***k***_***ERAD***_(***n***), and ***k***_***assem***_(***n***) are defined explicitly as functions of KIV-2 repeat number below.

The transcription (*k*_*tx*_(*n*)) and translation (*k*_*tl*_(*n*)) terms decrease with increasing isoform length:

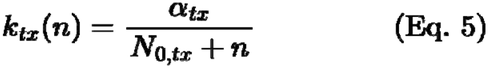

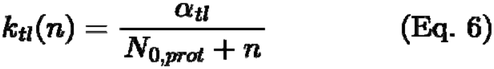

where ***α***_***tx***_ and ***α***_***tl***_ are scaling parameters derived from reported transcriptional and translational elongation rates^26^, while ***N***_***0***,***tx***_ = **16.36** and ***N***_***0***,***prot***_ = **11** represent the fixed non-KIV-2 portions of the *LPA* transcript and apo(a) protein, respectively, expressed in KIV-2 repeat equivalents^27^. These are derived from the ~90kb fixed genomic sequence divided by 5.5kb per repeat for ***N***_***0***,***tx***_ and from the 11 non-KIV-2 kringle-equivalent domains (KIV-1, KIV-3 through KIV-10, KV, and the protease domain for ***K***_***0***,***prot***_, more information is provided in the Supplemental Materials). ER processing is modeled as

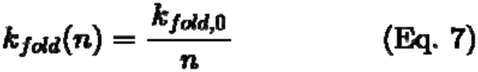

where ***k***_***fold***,***0***_ is the baseline ER-processing parameter. ERAD increases exponentially with repeat number:

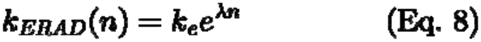

where ***k***_***e***_ is the baseline ERAD rate and ***λ*** is the per-repeat ERAD susceptibility parameter. The parameter ***λ*** is the primary parameter estimated from isoform-specific production data.

Finally, apo(a)-LDL assembly is represented by a Hill function:

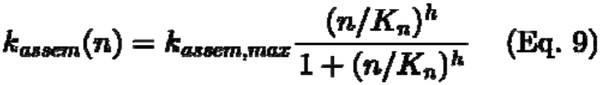

where ***k***_***assem***,***max***_ is the maximal assembly rate, ***K***_***n***_ is the repeat number producing half-maximal assembly, and ***h*** is the Hill coefficient. The half-maximal assembly repeat number ***K***_***n***_ = **8** was informed by the empirical observation in Mukamel et al.^14^ that Lp(a) concentration peaks near ***n*** ≈ **8** in 415,280 UK Biobank participants, rising with KIV-2 repeat number at very short isoforms before declining at longer isoforms, consistent with a structural threshold below which the kringle scaffold is insufficient for apo(a)-LDL assembly. The Hill coefficient ***h*** = **3** was chosen to reproduce this empirical transition and is not independently constrained by kinetic data. Parameter values and their biological interpretation are summarized in Table 1 below; derivations and literature justification are provided in Supplementary Methods.

**Table 1.**
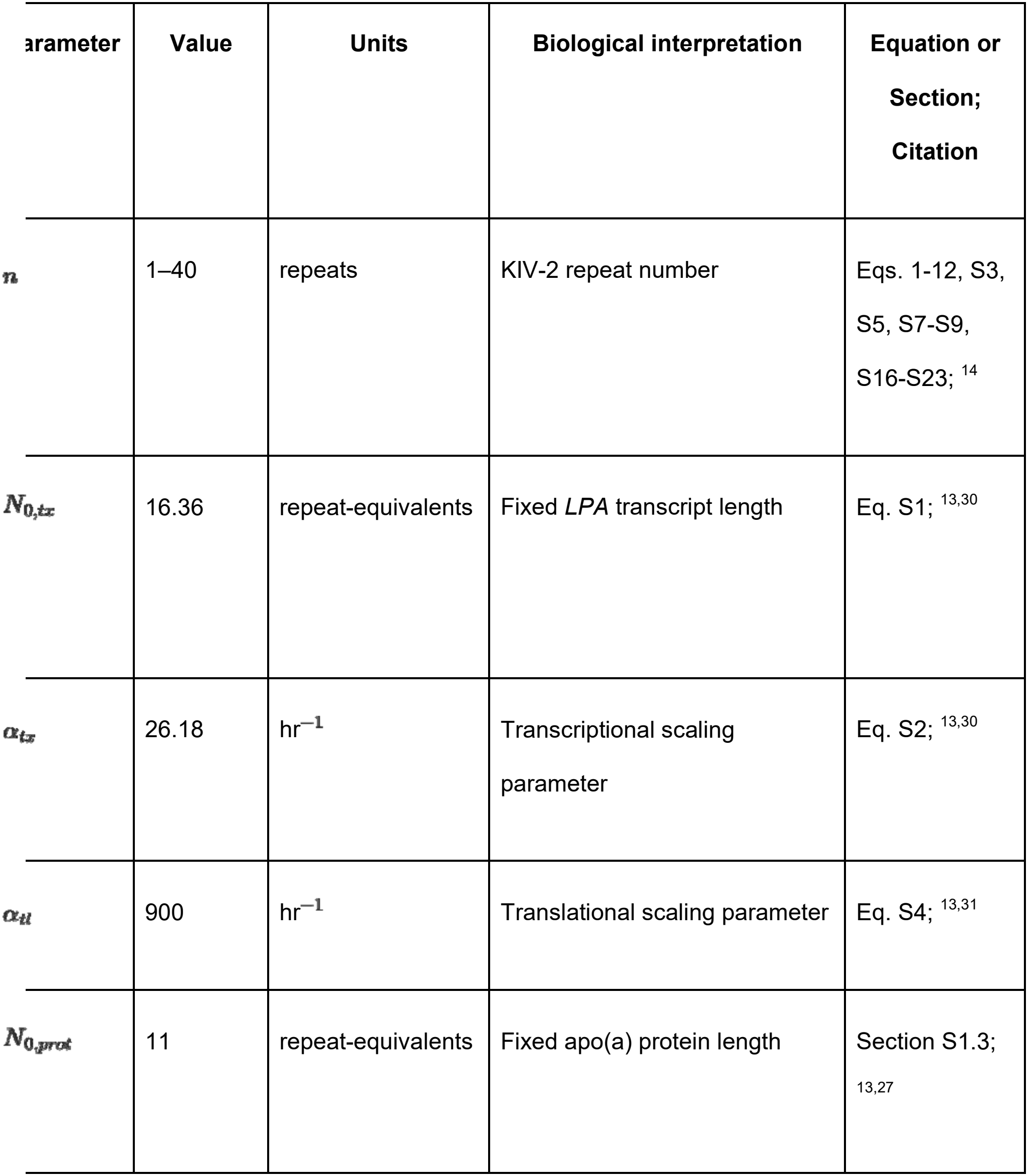
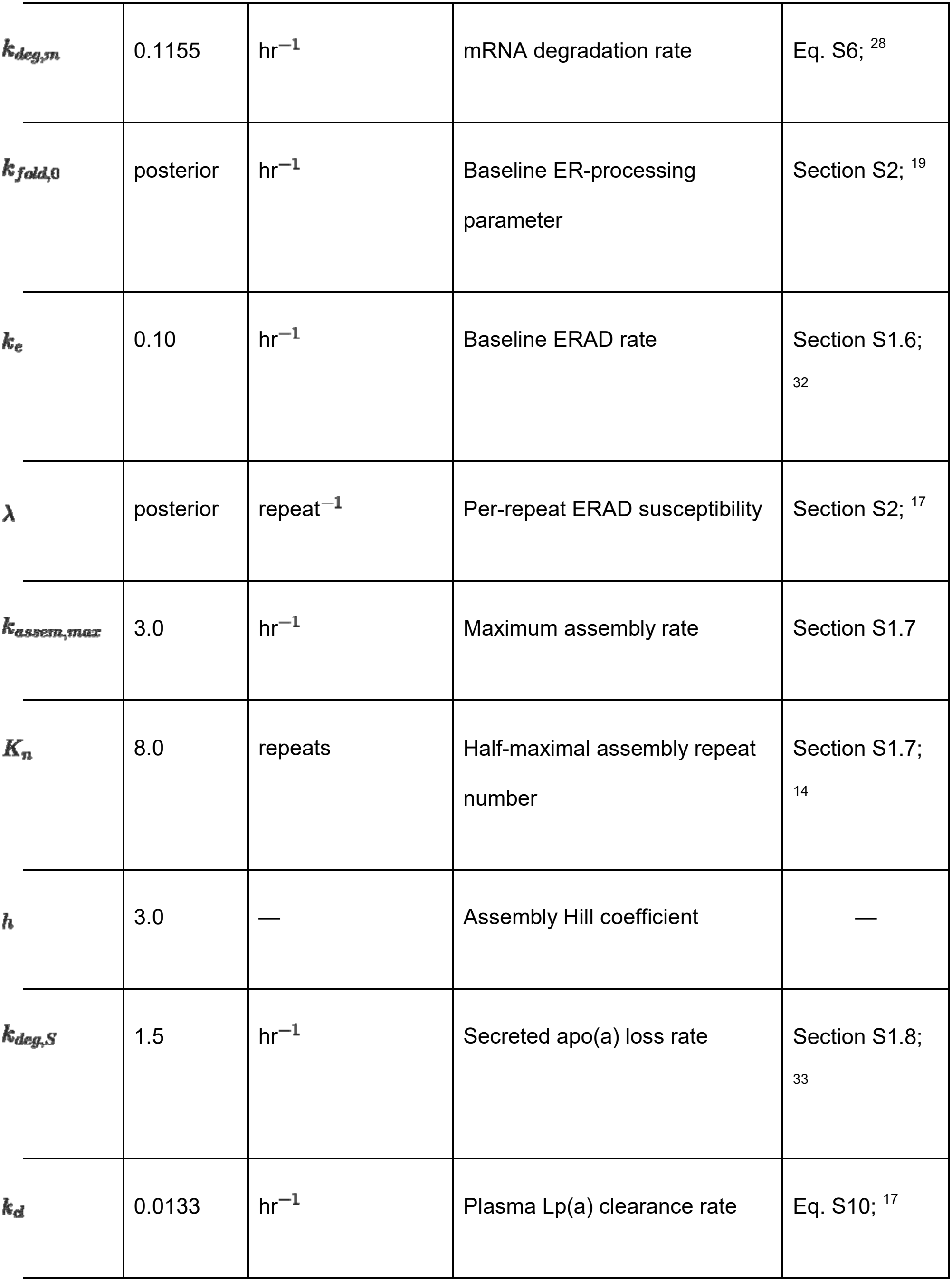
Model parameters. Parameter derivations, literature sources, prior distributions, calibration procedures, and computational implementation are provided in Supplementary Methods (“S”).

| **[illegible]arameter** | **Value** | **Units** | **Biological interpretation** | **Equation or Section; Citation** |
|---|---|---|---|---|
| *n* | 1–40 | repeats | KIV-2 repeat number | Eqs. 1-12, S3, S5, S7-S9, S16-S23; <sup>14</sup> |
| *N*<sub>0,*tx*</sub> | 16.36 | repeat-equivalents | Fixed *LPA* transcript length | Eq. S1; <sup>13,30</sup> |
| *α*<sub>*tx*</sub> | 26.18 | hr<sup>−1</sup> | Transcriptional scaling parameter | Eq. S2; <sup>13,30</sup> |
| *α*<sub>*tl*</sub> | 900 | hr<sup>−1</sup> | Translational scaling parameter | Eq. S4; <sup>13,31</sup> |
| *N*<sub>0,*prot*</sub> | 11 | repeat-equivalents | Fixed apo(a) protein length | Section S1.3; <sup>13,27</sup> |
| *k*<sub>*deg,m*</sub> | 0.1155 | hr<sup>−1</sup> | mRNA degradation rate | Eq. S6; <sup>28</sup> |
| *k*<sub>*fold*,0</sub> | posterior | hr<sup>−1</sup> | Baseline ER-processing parameter | Section S2; <sup>19</sup> |
| *k*<sub>*e*</sub> | 0.10 | hr<sup>−1</sup> | Baseline ERAD rate | Section S1.6; <sup>32</sup> |
| *λ* | posterior | repeat<sup>−1</sup> | Per-repeat ERAD susceptibility | Section S2; <sup>17</sup> |
| *k*<sub>*assem,max*</sub> | 3.0 | hr<sup>−1</sup> | Maximum assembly rate | Section S1.7 |
| *K*<sub>*n*</sub> | 8.0 | repeats | Half-maximal assembly repeat number | Section S1.7; <sup>14</sup> |
| *h* | 3.0 | — | Assembly Hill coefficient | — |
| *k*<sub>*deg,S*</sub> | 1.5 | hr<sup>−1</sup> | Secreted apo(a) loss rate | Section S1.8; <sup>33</sup> |
| *k*<sub>cl</sub> | 0.0133 | hr<sup>−1</sup> | Plasma Lp(a) clearance rate | Eq. S10; <sup>17</sup> |

### Parameterization and Steady State

Isoform-independent parameters were fixed from published kinetic measurements or calibration. The mRNA degradation rate was set to ***k***_***deg***,***m***_ = **0.1155** hr^−1^, corresponding to a 6-hour transcript half-life ^28^, and plasma clearance was set to ***k***_***cl***_ = **0.0133** hr^−1^ from the fractional catabolic rate reported by Rader et al. ^17^. Remaining fixed parameters were calibrated as described in Supplementary Methods.

Setting equations 1-4 derivatives to zero gives closed-form steady-state (ss) solutions (Supplemental Methods Equations 16-19). In particular,

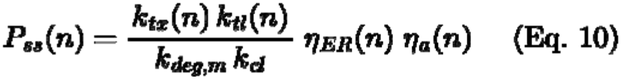

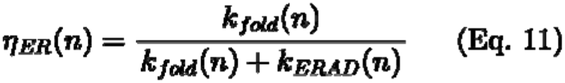

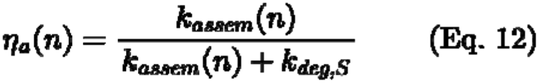

Where ***η***_***ER***_ is ER processing efficiency and ***η***_***a***_ is assembly efficiency, which these terms are branching-ratio efficiency terms derived from the steady-state solutions of Equations 1–4, representing the fraction of ER-resident apo(a) escaping ERAD via folding and the fraction of secreted apo(a) undergoing LDL assembly, respectively. Model predictions were normalized to the ***n*** = **14** isoform to match the convention used for the Rader et al. production-rate measurements^17^.

### Bayesian Inference and Model Analysis

The two parameters not independently constrained by available kinetic data, ***λ*** and ***k***_***fold***,***0***_, were estimated jointly using Bayesian inference. The likelihood was conditioned on four isoform-specific production-rate measurements from Rader et al. ^17^ at. ***n*** = **7, 14, 20, and 26** Weakly informative truncated-normal priors were used for both parameters, with prior centers of ***λ*** = **0.07** repeat^−1^ and ***k***_***fold***,***0***_ = **2.0** hr^−1^. Full prior specifications and sampling details are provided in the Supplementary Methods.

Model agreement with the Rader et al. ^17^ data was evaluated using a chi-squared goodness-of-fit statistic ^29^. We additionally performed normalized local sensitivity analysis across ***n*** = **1–40** to quantify the effect of each model parameter on steady-state plasma Lp(a), ER-resident apo(a), and ER processing efficiency. Sensitivities were evaluated at the posterior median parameter values. Complete equations, numerical procedures, and convergence diagnostics are provided in the Supplementary Methods.

## RESULTS

### The four-compartment ODE model recapitulates the inverse KIV-2/Lp(a) relationship

To mechanistically link KIV-2 copy number to circulating Lp(a) concentration, we constructed a four-compartment ODE system tracking cytoplasmic mRNA (***M***, Eq. 1), ER-resident apo(a) (***E***, Eq. 2), secreted extracellular apo(a) (***S***, Eq. 3), and plasma Lp(a) (***P***, Eq. 4), where all rate parameters are explicit functions of repeat number ***n***. Transcription (Eq. 5) and translation (Eq. 6) rates decrease with ***n*** as 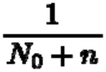 due to proportionally longer *LPA* pre-mRNA and ribosome transit time, respectively. ER folding rate (Eq. 7) decreases as 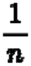 with isoform length, reflecting sequential co-translational processing of each kringle domain; and apparent ERAD rate (Eq. 8) increases exponentially with ***n***, reflecting the compounding per-repeat probability of misfolding and proteasomal targeting. Plasma Lp(a) production further depends on isoform-length-dependent assembly with LDL-apoB, modeled as a Hill function saturating above ***n*** ≈ **8** repeats (Eq. 9).

As a first test of model validity, we evaluated steady-state plasma Lp(a) ***P***_***ss***_(***n***)(Eq. 10) across the physiological KIV-2 range (***n*** = **1–40**) at calibrated prior parameter values and compared the normalized predictions to allele-specific apo(a) production rate data from Rader et al. ^17^ (Figure 2a). The model reproduces the empirically observed inverse relationship across isoforms spanning ***n*** = **7** to ***n*** = **26**. A goodness-of-fit test at the four Rader 1994 ^17^ reference isoforms (***n*** = **7, 14, 20, 26**) yielded 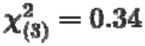 (***p*** = **0.951**), indicating that the prior parameterization is already consistent with the observed production rate gradient.

**Figure 2.**
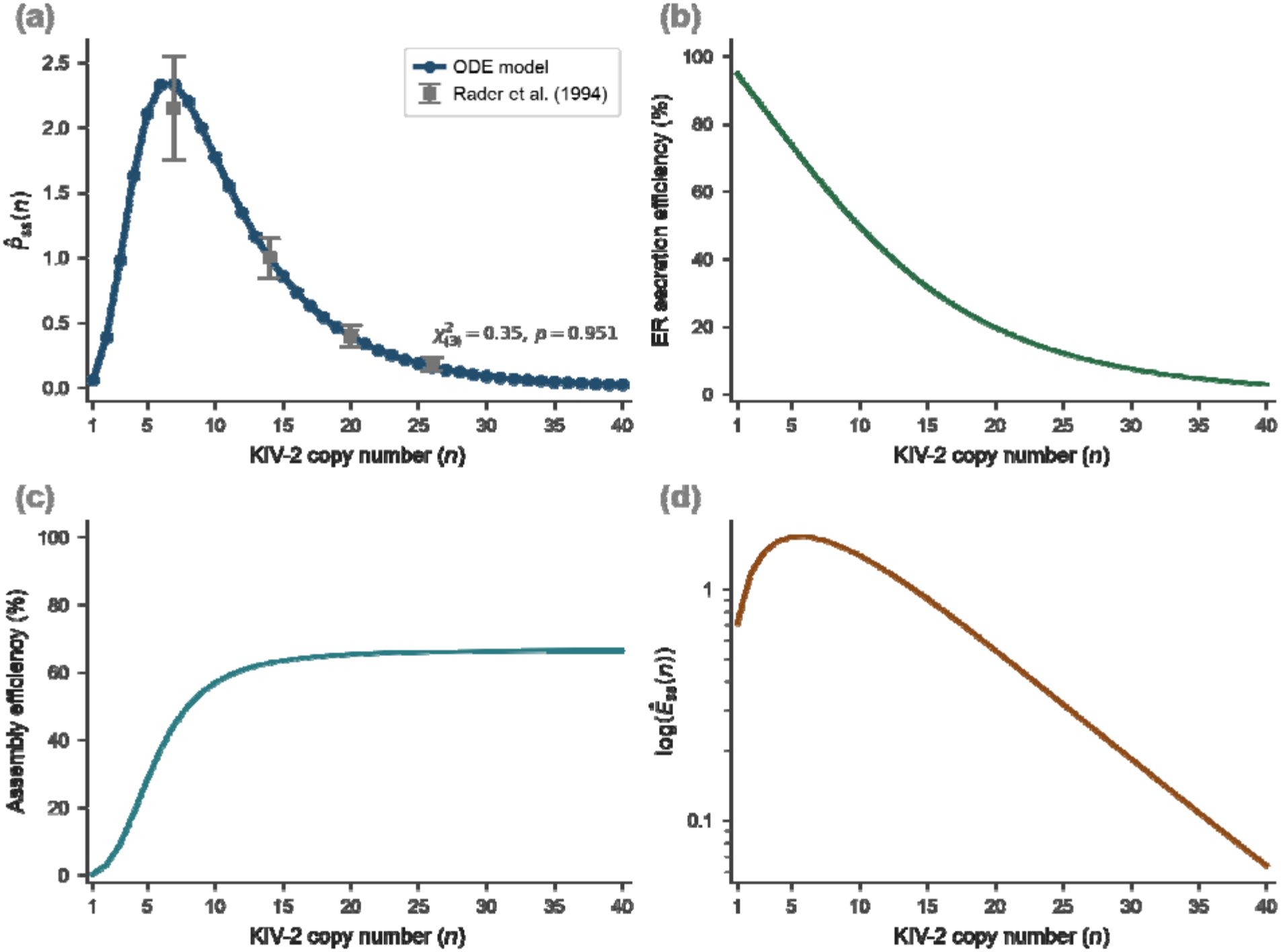
Steady-state model behavior across KIV-2 repeat number. (a) Normalized plasma Lp(a)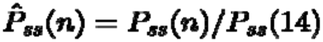 versus KIV-2 copy number, compared to allele-specific production rates from Rader et al. ^17^ (gray squares ± SEM;, 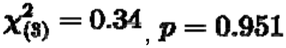). (b) ER secretion efficiency ***η*_*ER*_(*n***). (c) Assembly efficiency ***η*_*a*_(*n***). (d) Normalized ER apo(a) load ***Ê*_*ss*_(*n*)=*E*_*ss*_(*n*) /*E*_*ss*_(14)** on a log scale.

Figure 2b shows ER secretion efficiency (***η***_***ER***_; Eq. 11), which falls from near-unity at ***n*** = **1** to below 10% at ***n*** = **40**. This steep decline identifies ER processing/ERAD as a dominant isoform-length-dependent bottleneck in apo(a) production. By ***n*** ≈ **14**, fewer than half of synthesized apo(a) molecules escape ERAD, consistent with the reduced secretion efficiency of larger isoforms observed in the hepatocyte pulse-chase experiments by White et al. 19. Assembly efficiency (***η***_***a***_(***n***); Eq. 12) as shown in Figure 2c rises steeply from near-zero at ***n*** = **1** to a plateau near 66% above ***n*** ≈ **13**. Above this threshold, assembly efficiency is effectively constant and contributes no isoform-length dependence to Lp(a) production. Conversely, ER apo(a) load (Eq. S17) as shown in Figure 2d (plotted on a log scale) peaks at short isoforms around ***n*** ≈ **7** before declining monotonically at larger repeat numbers, reflecting the increasing imbalance between slowed folding and degradation at longer isoform lengths.

### Bayesian inference constrains ERAD kinetics and reveals posterior predictive uncertainty

Conditioning on the four isoform-specific production rate observations from Rader et al. ^17^ yielded well-converged posteriors for both ***λ*** and ***k***_***fold***,***0***_ (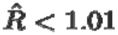 for all parameters across 4 chains × 2000 draws). The posterior for ***λ*** shifted downward from the prior center of 0.07 repeat ^−1^ to a posterior median of 0.065 repeat^−1^ (95% CI [0.032, 0.097] repeat ^−1^) with substantially reduced variance (Figure 3a), identifying it as the better-constrained of the two parameters. The posterior for ***k***_***fold***,***0***_ shifted from a prior center of 2.0 hr^−1^ to a posterior median of 2.19 hr^−1^ (95% CI [0.69, 3.99] hr^−1^) with tightened credible bounds (Figure 3b), consistent with the ER residence times observed in HepG2 pulse-chase experiments^19^. The joint posterior for (***λ, k***_***fold***,***0***_) indicates that the production rate data are sufficient to partially distinguish their effects, despite the small number of observations (Figure 3c).

**Figure 3.**
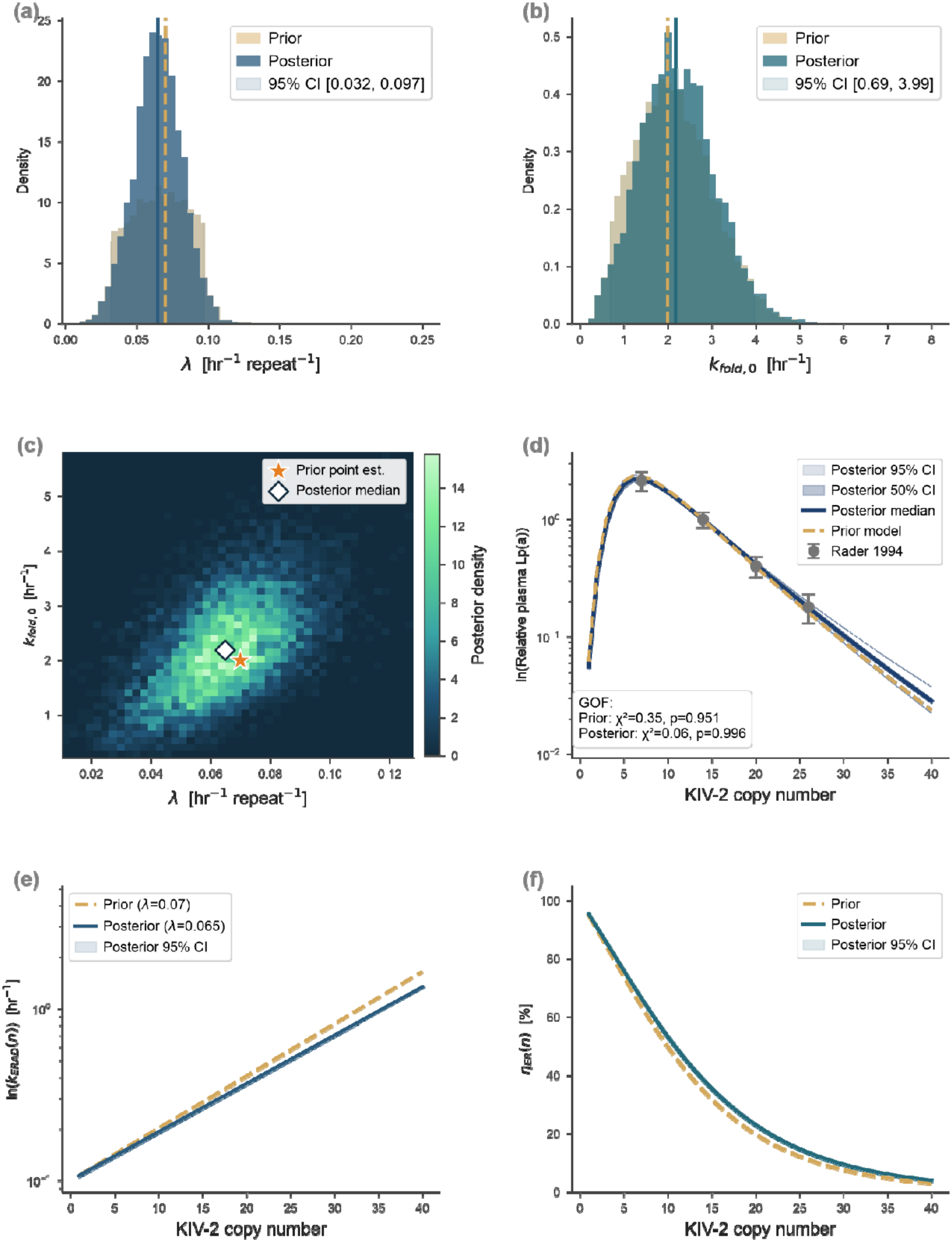
Bayesian prior-to-posterior update for ERAD kinetics and model predictions. (a) Marginal distributions for ***λ*** (ERAD per-repeat susceptibility, hr^−1^ repeat^−1^); dashed vertical line indicates prior point estimate (***λ*=0.07**); solid vertical line indicates posterior median (***λ=*0.065**, 95% CI [0.032, 0.097]); shaded band shows posterior 95% credible interval. (b) Marginal distributions for ***k*_*fold,0*_** (ER folding rate constant, hr^−**1**^); prior center 2.0 hr^−1^, posterior median 2.19 hr^−1^ (95% CI [0.69, 3.99]); same conventions as (a). (c) Joint 2D posterior density for **(*λ*, *k*_*fold,0*_)**; star indicates prior point estimate; diamond indicates posterior median. (d) Normalized plasma Lp(a) ***P*_*ss*_(*n*) /*P*_*ss*_(14)** versus KIV-2 copy number; dashed line shows prior model; solid line shows posterior median model; shaded bands show posterior 50% and 95% credible envelopes; gray points show Rader 1994 ^17^ production rate data (± SEM). (e) ERAD rate ***k*_*ERAD*_(*n*)=*k*_*e*_·*e*^*λn*^** on a log scale; dashed line shows prior, solid line shows posterior median, shaded band shows posterior 95% credible interval propagated across 500 posterior draws. (f) ER secretion efficiency ***η*_*ER*_(*n***) [%]; same conventions as (e). All posterior results are based on 4 chains × 2000 NUTS draws (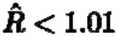), conditioned on isoform-specific production rate data from Rader et al. ^17^ at ***n*=7,14,20,26**.

The prior model already provided an acceptable fit to the Rader 1994 ^17^ data (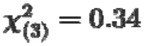, ***p*** = **0.951**, Fig 2a), and the posterior median model maintained this agreement ( 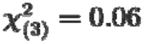, ***p*** = **0.996**, Fig 3d), confirming that the Bayesian update improved parameter precision without distorting the model’s ability to reproduce the observed production rate gradient. The posterior predictive 95% credible envelope encompassed all four data points, and the 50% envelope spanned approximately 0.3 log-units, comparable to the reported standard errors of the Rader ^17^ observations across the physiological KIV-2 range.

Propagating the posterior through the underlying rate functions revealed that uncertainty in ***λ*** translates to the uncertainty in ***k***_***ERAD***_(***n***) that grows exponentially with ***n***, where the exponential form amplifies small parameter differences into large rate differences (Figure 3e). Correspondingly, the posterior narrowed the credible band on ER secretion efficiency ***η***_***ER***_(***n***) most substantially at intermediate repeat numbers (***n*** = **10–25**), the range most directly constrained by the Rader ^17^ observations (Figure 3f). At ***n*** = **40**, the posterior 95% credible interval on ***η***_***ER***_ remained wide, reflecting the absence of experimental data at long isoform lengths and the compounding uncertainty introduced by the exponential ERAD model at the extremes of the physiological range.

### Sensitivity analysis identifies ERAD parameters as the dominant regulators of Lp(a) production

To determine which model parameters most strongly regulate each model output, we computed normalized local sensitivity coefficients (Eq. S25) for all 13 parameters across ***n*** ∈ **[1, 40]** using 10% differences at posterior median parameter values. Sensitivity was assessed for three outputs: (Fig 4a) plasma Lp(a) (***P***_***ss***_; Eq. 10), (Fig 4b) ER apo(a) load (***E***_***ss***_; Eq. S17), and (Fig 4c) ER secretion efficiency (***η***_***ER***_; Eq. 11).

**Figure 4.**
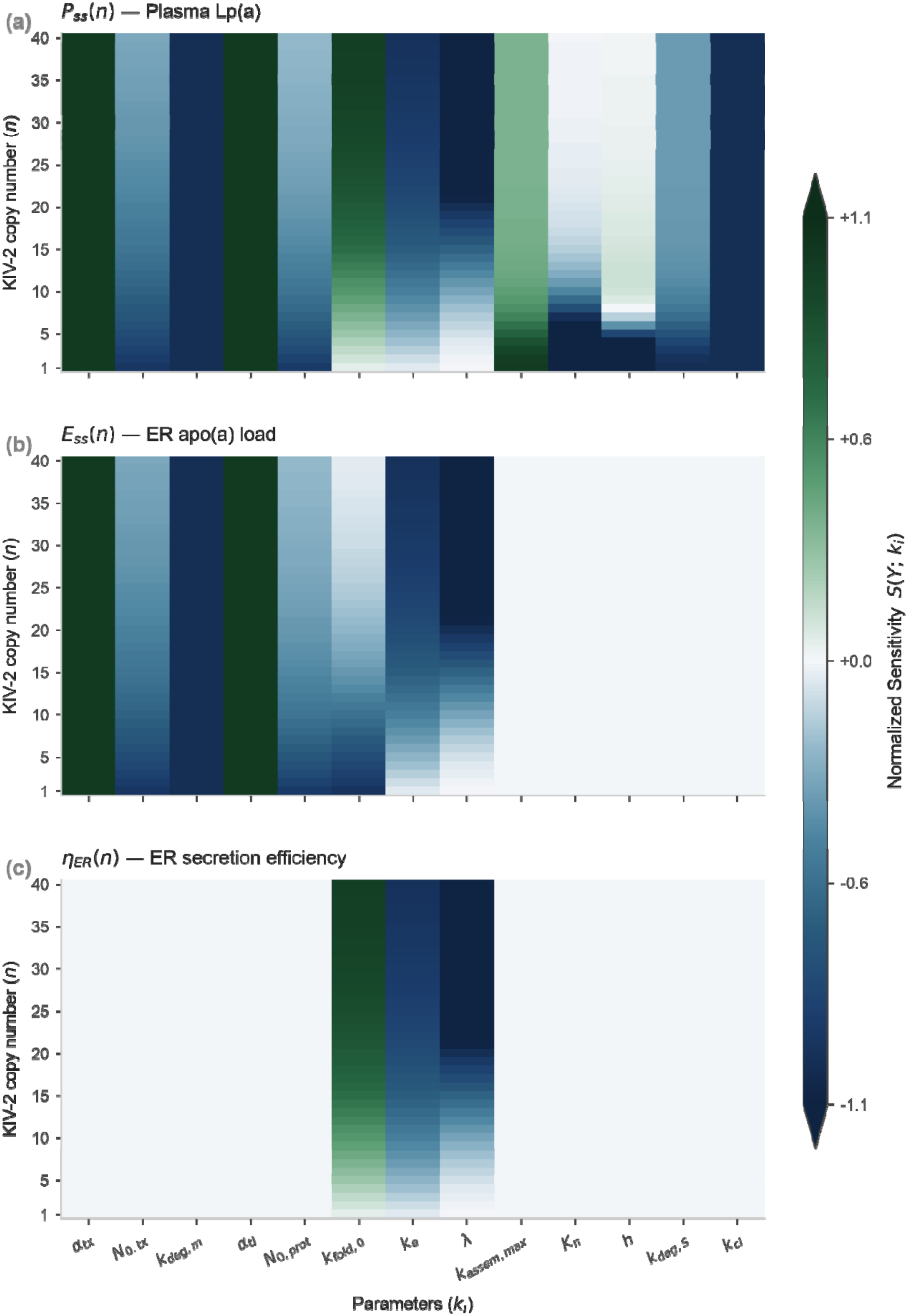
Normalized local sensitivity heatmaps. Sensitivity coefficients ***S*(*Y*;*k*_*i*_**) for (a) plasma Lp(a) ***P*_*ss*_**, (b) ER apo(a) load ***E*_*ss*_**, and (c) ER secretion efficiency ***η*_*ER*_**, evaluated at posterior median parameters. Warm colors indicate positive sensitivity; cool colors indicate negative sensitivity. KIV-2 copy number on the x-axis; model parameters on the y-axis.

The resulting sensitivity heatmaps (Figure 4) reveal a consistent pattern such that ***λ*** (ERAD per-repeat susceptibility) is one of the strongest negative determinants across the board, with sensitivity coefficients exceeding |***S***| > **1** across most of the KIV-2 range and rising steeply at large ***n***. The folding rate constant ***k***_***fold***,***0***_ exerts a positive influence on ***P***_***ss***_ and ***η***_***ER***_ of similar magnitude. In contrast, parameters governing upstream synthesis (***α***_***tx***_, ***α***_***tl***_, ***k***_***deg***,***m***_) and plasma clearance (***k***_***cl***_) maintain near-constant unit sensitivity coefficients across all ***n***, as expected from their role as linear scaling factors in the closed-form steady-state expressions. Assembly parameters (***k***_***assem***,***max***_, ***K***_***n***_, ***h***) produce their largest ***P***_***ss***_ sensitivity at low ***n*** (below the Hill function transition), and their influence on ***η***_***ER***_ is negligible. Together, these results confirm that the isoform-length dependence of Lp(a) production is predominantly encoded in the ERAD kinetics (***λ, k***_***e***_) and the ER processing rate (***k***_***fold***,***0***_), with upstream transcription and translation contributing proportional but length-insensitive scaling.

## DISCUSSION

### Mechanistic Interpretation of the Inverse KIV-2/Lp(a) Relationship

The four-compartment ODE model developed here recapitulates the empirically observed inverse relationship between KIV-2 copy number and circulating Lp(a) using rate functions grounded in the physical biochemistry of the *LPA* locus. The key mechanistic insight is that this relationship is not the product of any single rate-limiting step, but rather the compounded effect of three isoform-length-dependent processes acting in series: (1) decreased transcription and translation efficiency at larger ***n***, (2) slower ER folding due to the proportionally greater number of kringle domains requiring sequential co-translational processing, and (3) exponentially increasing ERAD flux (under the assumption of exponential ERAD kinetics) that disproportionately degrades longer isoforms before secretion. Of these, ER processing and ERAD together account for the dominant isoform-length dependence, by ***n*** = **14**, fewer than 50% of synthesized apo(a) molecules are successfully secreted, quantitatively consistent with the intracellular degradation fractions inferred from the pulse-chase experiments of White et al. ^19^.

This mechanistic decomposition has a direct parallel in the kinetic tracer literature. Rader et al. ^17^ showed that the ~12-fold difference in plasma Lp(a) between the S1 (***n*** ≈ **7**) and S4 (***n*** ≈ **26**) isoforms is driven entirely by differences in hepatic production rate, with fractional catabolic rate statistically indistinguishable across isoforms. The present model reproduces this production rate gradient while providing an explicit intracellular mechanism that the tracer studies themselves could not resolve. Notably, the model assigns the production rate differences to ER processing rather than upstream synthesis, consistent with the molecular evidence that secretion-competent apo(a) is rate-limited by ER quality control rather than by transcription ^16–19^.

### ERAD Kinetics are the Dominant Regulator of Isoform-Length-Dependent Lp(a) Production

The sensitivity heatmaps identify ***λ***, the per-repeat ERAD susceptibility coefficient, as the single most influential parameter in the model. Its normalized sensitivity coefficient for plasma Lp(a) exceeds |***S***(***P***_***ss***_; ***λ***)| > **1** across most of the physiological KIV-2 range and rises steeply at large (***n*** > **15**) isoforms, meaning that a given fractional change in ***λ*** produces a proportionally larger change in ***P***_***ss***_ for long isoforms than for short ones. This behavior arises directly from the exponential ERAD model (Eq. 8): even a small increase in the per-repeat probability of incomplete or inefficient folding, reflecting the additional co-translational processing steps required for each kringle repeat, is multiplied across every kringle domain in the stack, producing compounding reductions in secretion efficiency that grow with isoform length. No other parameter in the model exhibits this isoform-length-dependent amplification.

In contrast, parameters governing upstream synthesis (e.g., ***α***_***tx***_, ***α***_***tl***_, and ***k***_***deg***,***m***_) each maintain a sensitivity coefficient near ±**1** regardless of ***n***. This means they scale Lp(a) production up or down proportionally, but cannot explain why production differs so dramatically across isoforms. Similarly, ***k***_***fold***,***0***_ has a sensitivity coefficient near +**1** for ***P***_***ss***_ across the full KIV-2 range, confirming that it acts as a global throughput parameter rather than a determinant of isoform-length specificity. Taken together, the sensitivity analysis supports the conclusion that, under the assumed functional forms, the isoform-length dependence of Lp(a) production is predominantly encoded in the ERAD kinetics, not in transcription or translation.

The sensitivity pattern for ER apo(a) load ***E***_***ss***_ is the mirror image of that for ***P***_***ss***_, except for ***k***_***fold***,***0***_parameters that increase secretion (e.g., ***λ***) reduce intracellular accumulation, while parameters that impair secretion (e.g., ***k***_***fold***_) drive apo(a) buildup in the ER. For individuals carrying long KIV-2 isoforms, the model therefore predicts not only lower circulating Lp(a) but also substantially greater ER apo(a) burden (that is retained and degraded rather than secreted), with potential downstream consequences for hepatic stress that is not captured by plasma Lp(a) measurements alone. These results also raise a potentially clinically relevant consideration for therapeutic targeting of Lp(a). RNA-based therapies such as antisense oligonucleotides and siRNAs suppress apo(a) synthesis within hepatocytes ^22–24^, reducing ER input and therefore potentially relieving isoform-dependent ER burden. In contrast, small-molecule inhibitors such as muvalaplin act downstream by preventing apo(a)-apoB assembly ^25^, leaving intracellular apo(a) biosynthesis and ER load unaffected. Because our model predicts substantial isoform-dependent apo(a) accumulation within the ER, these two therapeutic classes are therefore predicted to have distinct intracellular consequences that may differ across apo(a) isoforms. Transient liver-enzyme elevations have been reported in clinical trials of pelacarsen and some siRNA therapies ^21,22^, though these are likely attributable in part to delivery-related hepatotoxicity rather than target-mediated effects on ER apo(a) burden.

Muvalaplin, which acts downstream of ER processing, has thus far shown no concurrent elevations in liver enzymes ^25^. These observations do not establish a causal relationship between isoform-dependent ER burden and hepatic safety, but they motivate investigation of whether KIV-2 isoform length contributes to inter-individual differences in hepatic responses to Lp(a)-targeted therapies.

### Bayesian Inference and Parameter Identifiability

The Bayesian analysis confirms that both ***λ*** and ***k*_*fold*,0_** are identifiable from the Rader 1994 ^17^ production rate data, though with differing degrees of constraint. The posterior for *λ* narrows substantially relative to the prior, shifting from a prior center of 0.07 per repeat ^−1^ to a tighter posterior consistent with the observed ~12-fold production rate gradient across the S1– S4 isoforms. The posterior for ***k*_*fold*,0_** is less tightly constrained, reflecting the fact that its primary effect is to scale the overall production rate rather than alter its isoform-length dependence. The four Rader ^17^ data points, which are normalized to ***n*=14**, provide little leverage on an absolute scaling parameter. This is an inherent identifiability limitation of fitting to relative rather than absolute production rates, and would be resolved by conditioning on absolute plasma Lp(a) concentrations from a population cohort in future work.

### Model Limitations and Sources of Error

Several simplifying assumptions warrant discussion. First, the model treats each KIV-2 repeat as contributing identically to ERAD susceptibility, implicitly assuming that all kringle domains have the same probability of incomplete or inefficient folding and the same interaction with ER chaperones. In reality, there is structural heterogeneity among the KIV types: KIV-1, KIV-3 through KIV-10, and the KIV-2 repeats differ in their disulfide bond partners and glycosylation sites ^13^, and the exponential ERAD model is therefore an approximation of a more complex per-domain quality control process. A more granular model could assign domain-specific misfolding probabilities, though this would require per-domain kinetic measurements that are not currently available. Additionally, while the model treats ER processing efficiency as the product of competing folding and ERAD rates, the available secretion data constrain only their combined effect on ***η*_*ER*_** and cannot independently distinguish whether the isoform-length dependence arises primarily from slowed folding or accelerated ERAD-mediated degradation.

Second, beyond KIV-2 copy number, the *LPA* locus harbors extensive functional genetic variation that modifies Lp(a) expression^27^. For example, known splice-site and loss-of-function variants (e.g., rs41272114, rs41259144) generate “null” alleles that prevent Lp(a) protein production from the affected haplotype^27^. Because *LPA* expression is co-dominant, circulating Lp(a) in non-homozygous carriers is driven entirely by the remaining functional allele. The present ODE model represents a single functional allele and does not explicitly simulate compound haplotype interactions, allele-specific silencing, or additional non-KIV-2 regulatory variants that independently modulate expression rates ^27^.

Third, the model operates at steady state and does not account for the dynamic response of ER proteostasis to sustained apo(a) synthesis. Under conditions of high expression or long isoforms, the ER load ***E*_*ss*_** increases substantially (more than 100-fold from ***n*=1 to *n*=40)**, which in a real hepatocyte would likely activate the unfolded protein response (UPR) and upregulate chaperone expression and ERAD capacity ^30^. These adaptive feedbacks are not included in the present model and represent a meaningful source of divergence between model predictions and *in vivo* behavior at long repeat numbers.

Fourth, the assembly Hill function parameters (***K*_*n*_=8,*h*=3**) were calibrated from the empirical observation that the KIV-2/Lp(a) relationship attenuates below ***n* ≈12** ^14^, but the molecular basis of this threshold is not quantitatively characterized. The Hill coefficient ***h*=3** is consistent with cooperative structural behavior but is not independently constrained by data, and model predictions at very short isoforms (***n* <5**) should therefore be interpreted with caution.

Finally, the Rader 1994 ^17^ dataset used for Bayesian inference comprises only four isoform-specific data points from a small number of subjects, with production rates estimated from radiolabeled tracer kinetics that carry their own measurement uncertainty. The digitized standard errors used here are approximate, and the likelihood function assumes Gaussian observation noise, which may not fully capture the heavy tails of inter-individual production rate variability. Furthermore, subjects in the Rader 1994 cohort were selected based on apo(a) isoform phenotyping rather than *LPA* genotyping, and were not screened for known loss-of-function variants such as rs41272114 or rs41259144. Individuals carrying null alleles on one haplotype would present with isoform-specific production rates driven entirely by the functional allele, potentially confounding the isoform-size-to-production-rate mapping that the model is calibrated against.

### Conclusions and Future Directions

This work presents the first quantitative ODE framework linking KIV-2 variable nucleotide tandem repeat copy number to hepatic Lp(a) production through explicit mechanistic rate functions for transcription, translation, ER folding, ERAD, and Lp(a) assembly. The model recapitulates the empirically observed inverse KIV-2/Lp(a) relationship and identifies ERAD kinetics, specifically the per-repeat susceptibility coefficient ***λ***, as the dominant determinant of isoform-length-dependent variation in apo(a) secretion. Bayesian inference confirms that *λ* is well-identified from existing production rate data, while the absolute folding rate ***k*_*fold*,0_** would benefit from additional constraint via absolute Lp(a) concentration measurements across a wider isoform range.

From a cardiovascular risk perspective, these results provide a mechanistic rationale for why KIV-2 copy number explains 40–70% of inter-individual Lp(a) variance ^12,13,15^. The exponential amplification of ERAD susceptibility with repeat number creates a highly nonlinear mapping from genetic variation to protein secretion; small differences in *λ*are therefore predicted to produce clinically meaningful differences in plasma Lp(a). Future extensions of this framework should incorporate: (1) dynamic intracellular feedback systems linking ER load to chaperone upregulation and expanded ERAD capacity; (2) recalibrate against more samples and recalibrate against modern, high-resolution stable-isotope tracer kinetics to obtain allele- and isoform-specific secretion rate data; and (3) expansion of KIV-2 isolated system into a haplotype framework that explicitly accounts for functional genetic modifiers (such as loss-of-function null variants, splice site mutations, and promoter single nucleotide polymorphisms) acting co-dominantly alongside allele-specific KIV-2 repeat length ^27^.

## STUDY HIGHLIGHTS

### What is the current knowledge on the topic?

KIV-2 copy number is inversely associated with plasma Lp(a) concentrations, but the intracellular mechanisms underlying isoform-dependent production remain poorly characterized.

### What question did this study address?

Which intracellular biosynthetic processes drive the inverse relationship between KIV-2 repeat number and plasma Lp(a), and how does isoform length influence intracellular apo(a) accumulation?

### What does this study add to our knowledge?

We developed a four-compartment ODE model of apo(a) biosynthesis parameterized by KIV-2 repeat number. The model recapitulates the inverse KIV-2/Lp(a) relationship, identifying ER processing and ER-associated degradation (ERAD) as the primary determinants of isoform-dependent production. Longer isoforms also predict greater intracellular ER apo(a) burden.

### How might this change drug discovery, development, and/or therapeutics?

The model predicts distinct intracellular consequences of RNA-based therapies and small-molecule assembly inhibitors, potentially varying with KIV-2 isoform length.

## RESOURCE AVAILABILITY

All data and code are available on GitHub at the repository accompanying this work ([Lp(a)_ODE](https://github.com/caterer-z-t/Lp-a-_ODE)).

## ACKNOWLEDGMENTS

This work was supported by the National Institutes of Health under grant numbers K01 HL157658, R01 HL172887, and F31 HL188874, as well as the National Science Foundation under grant number 2022138. The authors thank Drs. Peter Anderson and Martin Breuss (University of Colorado Anschutz Medical Campus) and Dr. Timothy Whitehead (University of Colorado Boulder) for their thoughtful review and feedback on the manuscript. During the preparation of this work, the authors used Anthropic’s Claude (Sonnet 4.6) to assist in drafting the initial Python ODE and Bayesian inference code, generating code for manuscript figures, editing the text for conciseness and clarity, and cross-validating the mathematical model specifications against the code implementation. All AI-assisted content was independently reviewed, edited, and verified by the authors, who take full responsibility for the accuracy, integrity, and final content of this manuscript.

## AUTHOR CONTRIBUTIONS

Conceptualization, methodology, software, formal analysis, investigation, visualization, data curation, writing – original draft, Z.T.C. Writing – review & editing: Z.T.C., E.M.L., M.G., C.L.A., K.S., C.R.G., and M.S. Supervision, funding acquisition, and resources: M.S., C.R.G., and K.S.

