## Supplementary Materials for "An Ordinary Differential Equations Framework for Lipoprotein(a) Expression Dynamics as a Function of Copy Number Variation Length"

### **S1. Model Formulation**

#### **S1.1 Model States and Assumptions**

The model describes apo(a) biosynthesis and Lp(a) particle assembly using four sequential state variables representing discrete biological compartments:

●	**M**: cytoplasmic *LPA* mRNA abundance;

●	**E**: ER-resident apo(a) protein abundance;

●	**S**: secreted extracellular apo(a) prior to productive assembly with LDL; and

●	**P**: circulating plasma Lp(a) abundance.

The independent variable *t* denotes time in hours. KIV-2 repeat number
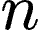
<https://saxarona.github.io/mathjax-viewer/?input=n#2> is treated as a continuous parameter evaluated over
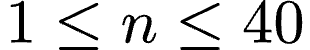
<https://saxarona.github.io/mathjax-viewer/?input=1%20%5Cleq%20n%20%5Cleq%2040#2>^1^, although individual biological isoforms correspond to integer repeat numbers ^2^. The resulting ODE system is Equations 1–4 of the main text.

The model rests on four simplifying assumptions. First, each compartment is treated as a well-mixed pool, so individual molecular events within a compartment are not explicitly resolved. Second, all inter-compartment transitions are represented by first-order or effective first-order rate terms. Third, KIV-2 repeat number is assumed to be the dominant structural determinant of isoform-dependent kinetics; contributions from sequence variation outside the KIV-2 VNTR are not modeled. Fourth, plasma clearance is assumed to be isoform-length-independent, consistent with the absence of statistically significant differences in fractional catabolic rate across isoforms reported by Rader 1994 ^3^.

#### **S1.2 Transcription Rate**

The LPA gene contains a large fixed-sequence region together with the polymorphic KIV-2 VNTR. Each KIV-2 repeat contributes approximately
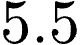
<https://saxarona.github.io/mathjax-viewer/?input=5.5#2> kilobases (kb) of genomic sequence ^4^, and the fixed non-KIV-2 portion of the gene is approximately 90 kb ^2,4^. Expressing fixed-sequence length in units of one KIV-2 repeat gives:

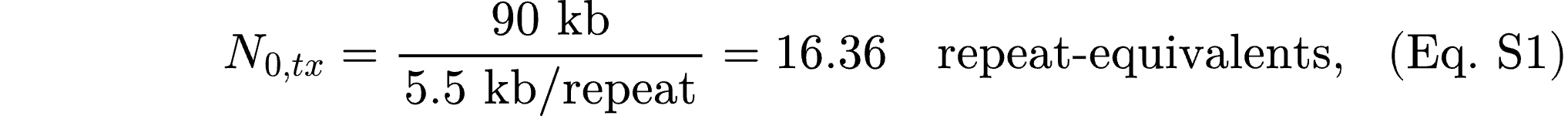
<https://saxarona.github.io/mathjax-viewer/?input=N_%7B0%2Ctx%7D%20%3D%20%5Cfrac%7B90~%5Ctext%7Bkb%7D%7D%7B5.5~%5Ctext%7Bkb%2Frepeat%7D%7D%20%3D%2016.36%20%5Cquad%20%5Ctext%7Brepeat-equivalents%2C%7D%20%5Ctag%7BEq.%20S1%7D#0>

so an allele carrying *n* KIV-2 repeats has an effective transcript length of
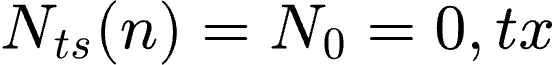
<https://saxarona.github.io/mathjax-viewer/?input=N_%7Bts%7D(n)%20%3D%20N_0%3D%7B0%2Ctx%7D#2> + n. At an RNA polymerase II elongation rate of
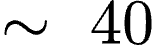
<https://saxarona.github.io/mathjax-viewer/?input=%5Csim%5C%2040#2> nucleotides (nt)/s ^5^, the time required to transcribe one KIV-2 repeat equivalent is
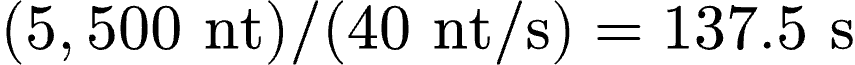
<https://saxarona.github.io/mathjax-viewer/?input=(5%2C500~%5Ctext%7Bnt%7D)%2F(40~%5Ctext%7Bnt%2Fs%7D)%20%3D%20137.5~%5Ctext%7Bs%7D#2>, corresponding to a transcriptional rate scale of:

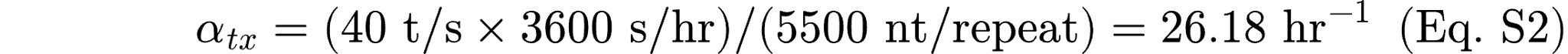
<https://saxarona.github.io/mathjax-viewer/?input=%5Calpha_%7Btx%7D%20%3D%20(40%20~%5Ctext%7Bt%2Fs%7D%20%5Ctimes%203600~%5Ctext%7Bs%2Fhr%7D)%20%2F%20(5500~%5Ctext%7Bnt%2Frepeat%7D)%20%3D%2026.18~%5Ctext%7Bhr%7D%5E%7B-1%7D%20%5Ctag%7BEq.%20S2%7D#0>

The effective transcription rate is therefore:

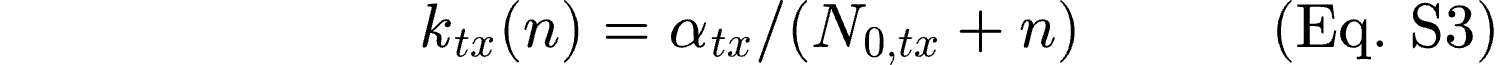
<https://saxarona.github.io/mathjax-viewer/?input=k_%7Btx%7D(n)%20%3D%20%5Calpha_%7Btx%7D%20%2F%20(N_%7B0%2Ctx%7D%20%2B%20n)%20%5Ctag%7BEq.%20S3%7D#0>

which decreases monotonically with
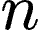
<https://saxarona.github.io/mathjax-viewer/?input=n#2> as each additional KIV-2 repeat proportionally increases elongation time. Because the analysis focuses on relative rather than absolute production,
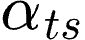
<https://saxarona.github.io/mathjax-viewer/?input=%5Calpha_%7Bts%7D#2> functions as a scaling constant that cancels upon normalization to the reference isoform.

#### **S1.3 Translation Rate**

Apo(a) is composed of multiple kringle and protease domains. Each kringle domain contains approximately 80 amino acids ^2^, and the fixed non-KIV-2 portion of apo(a) contains approximately 11 kringle-equivalent domains, corresponding to KIV-1, KIV-3 through KIV-10, KV, and the protease domain ^1^. We therefore define:

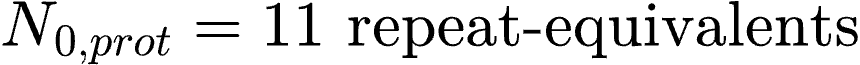
<https://saxarona.github.io/mathjax-viewer/?input=N_%7B0%2Cprot%7D%20%3D%2011%5C%20%5Ctext%7Brepeat-equivalents%7D#0>

as the fixed protein-length offset, giving a total effective protein length of
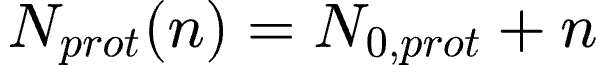
<https://saxarona.github.io/mathjax-viewer/?input=N_%7Bprot%7D(n)%20%3D%20N_%7B0%2Cprot%7D%20%2B%20n#2>. Assuming a ribosomal elongation rate of 4 amino acids (aa)/s ^6^ and an effective polysome occupancy of five ribosomes per mRNA, the translational rate scale is:

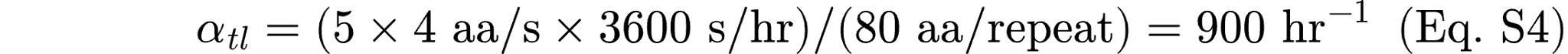
<https://saxarona.github.io/mathjax-viewer/?input=%5Calpha_%7Btl%7D%20%3D%20(5%20%5Ctimes%20%204~%5Ctext%7Baa%2Fs%7D%20%5Ctimes%20%203600~%5Ctext%7Bs%2Fhr%7D)%20%2F%20(80~%5Ctext%7Baa%2Frepeat%7D)%20%3D%20900~%5Ctext%7Bhr%7D%5E%7B-1%7D%20%5Ctag%7BEq.%20S4%7D#0>

and the per-mRNA translation rate is:

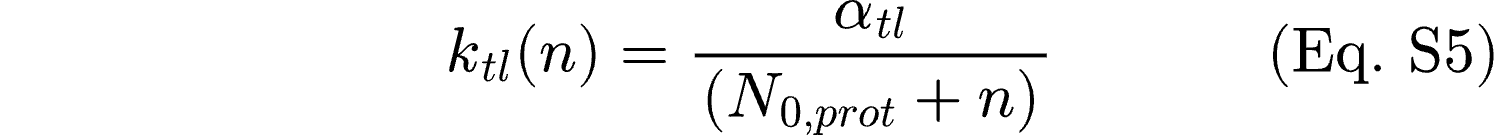
<https://saxarona.github.io/mathjax-viewer/?input=k_%7Btl%7D(n)%20%3D%20%5Cfrac%7B%5Calpha_%7Btl%7D%7D%7B(N_%7B0%2Cprot%7D%20%2B%20n)%7D%20%5Ctag%7BEq.%20S5%7D#0>

Increasing KIV-2 copy number thus increases effective protein length and reduces the rate at which completed apo(a) molecules are produced from a given mRNA pool.

#### **S1.4 mRNA Degradation**

Cytoplasmic LPA mRNA degradation is modeled as a first-order process with rate constant:

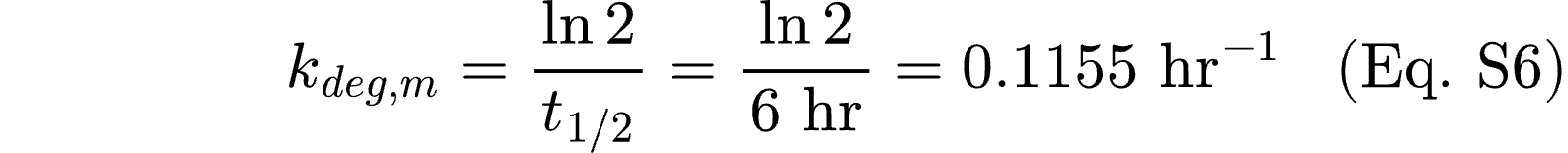
<https://saxarona.github.io/mathjax-viewer/?input=k_%7Bdeg%2Cm%7D%20%3D%20%5Cfrac%7B%5Cln%202%7D%7Bt_%7B1%2F2%7D%7D%20%3D%20%5Cfrac%7B%5Cln%202%7D%7B6~%5Ctext%7Bhr%7D%7D%20%3D%200.1155~%5Ctext%7Bhr%7D%5E%7B-1%7D%20%5Ctag%7BEq.%20S6%7D#0>

corresponding to an assumed transcript half-life of 6 hours ^7^. This parameter is held constant across isoforms because the model does not represent repeat-length-dependent differences in mRNA stability.

#### **S1.5 ER Processing Rate**

Newly translated apo(a) undergoes co-translational and post-translational folding, disulfide bond formation (three per kringle), N-linked glycosylation, and chaperone cycling within the ER before becoming secretion-competent ^8,9^. These steps are represented by a single processing rate. Because each KIV-2 repeat adds one domain requiring sequential processing, we assume that the characteristic ER processing time increases approximately linearly with
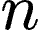
<https://saxarona.github.io/mathjax-viewer/?input=n#2>, giving:

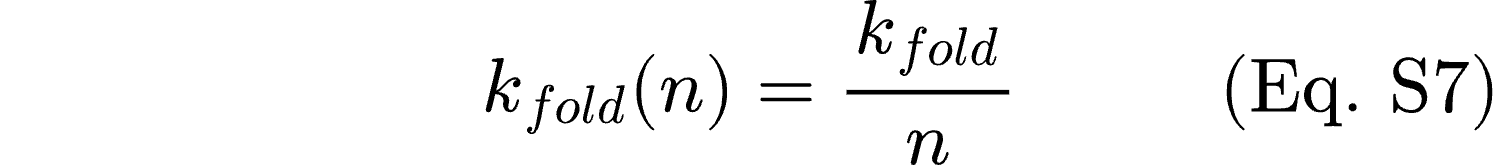
<https://saxarona.github.io/mathjax-viewer/?input=k_%7Bfold%7D(n)%20%3D%20%5Cfrac%7Bk_%7Bfold%7D%7D%7Bn%7D%20%5Ctag%7BEq.%20S7%7D#0>

where
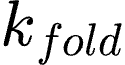
<https://saxarona.github.io/mathjax-viewer/?input=k_%7Bfold%7D#2> has units of
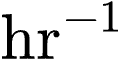
<https://saxarona.github.io/mathjax-viewer/?input=%5Ctext%7Bhr%7D%5E%7B-1%7D#2>. The prior center
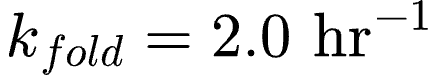
<https://saxarona.github.io/mathjax-viewer/?input=k_%7Bfold%7D%20%3D%202.0~%5Ctext%7Bhr%7D%5E%7B-1%7D#2> was selected to produce an ER residence time of approximately 4 hours at
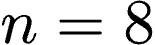
<https://saxarona.github.io/mathjax-viewer/?input=n%20%3D%208#2>, consistent with the intracellular apo(a) processing timescales observed in HepG2 pulse-chase experiments ^8,9^. Because available data do not independently constrain the absolute processing rate,
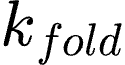
<https://saxarona.github.io/mathjax-viewer/?input=k_%7Bfold%7D#2> is estimated jointly with
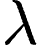
<https://saxarona.github.io/mathjax-viewer/?input=%5Clambda#2> via Bayesian inference (Section S2). This representation is intentional as the model does not resolve individual chaperone interactions or glycosylation events, but instead captures their aggregate effect on the rate of productive ER processing.

#### **S1.6 ER-Associated Degradation (ERAD)**

ER-associated degradation (ERAD) removes incomplete or inefficient folding of apo(a) from the ER via the ubiquitin–proteasome system ^8,10^. Larger isoforms present more kringle domains per molecule ^2^, each a potential site for misfolding or chaperone escape, so ERAD susceptibility is expected to increase with
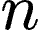
<https://saxarona.github.io/mathjax-viewer/?input=n#2>. We model this dependence using an exponential function:

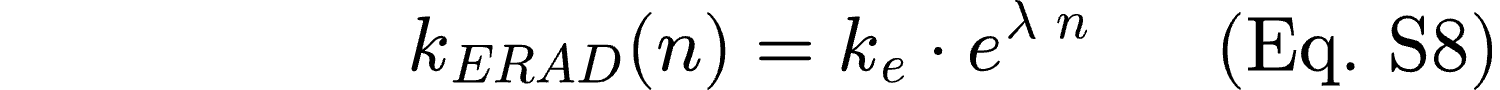
<https://saxarona.github.io/mathjax-viewer/?input=k_%7BERAD%7D(n)%20%3D%20k_e%20%5Ccdot%20e%5E%7B%5Clambda%5C%20n%7D%20%5Ctag%7BEq.%20S8%7D#0>

where
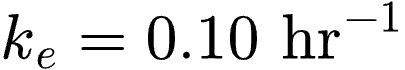
<https://saxarona.github.io/mathjax-viewer/?input=k_%7Be%7D%20%3D%200.10~%5Ctext%7Bhr%7D%5E%7B-1%7D#2> is the baseline ERAD rate constant and
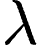
<https://saxarona.github.io/mathjax-viewer/?input=%5Clambda#2> (units: repeat
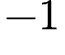
<https://saxarona.github.io/mathjax-viewer/?input=%5E%7B-1%7D#2>) is the per-repeat susceptibility coefficient.

#### **S1.7 Apo(a)–LDL Assembly**

Secreted apo(a) must form a covalent disulfide bond with apoB-100 on an LDL particle to generate a circulating Lp(a) particle ^11^. Very short isoforms lack sufficient kringle scaffold to productively present the Cys-4057 binding interface ^2^, introducing a structural threshold below which assembly is inefficient ^12^. We represent productive assembly using a Hill function:

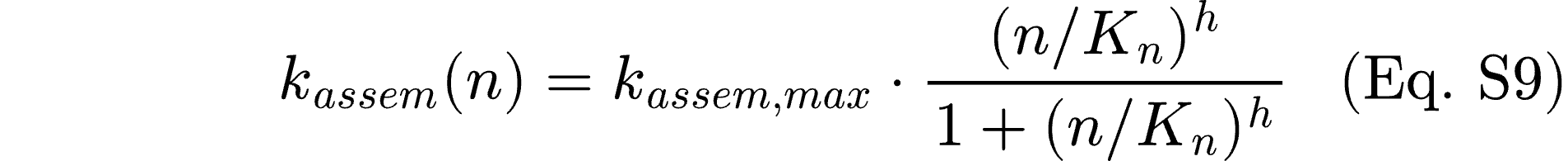
<https://saxarona.github.io/mathjax-viewer/?input=k_%7Bassem%7D(n)%20%3D%20k_%7Bassem%2Cmax%7D%20%5Ccdot%20%5Cfrac%7B(n%2FK_n)%5Eh%7D%7B1%20%2B%20(n%2FK_n)%5Eh%7D%20%5Ctag%7BEq.%20S9%7D#0>

with
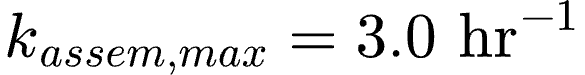
<https://saxarona.github.io/mathjax-viewer/?input=k_%7Bassem%2C%20max%7D%20%3D%203.0~%5Ctext%7Bhr%7D%5E%7B-1%7D#2> (maximum assembly rate),
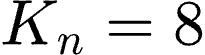
<https://saxarona.github.io/mathjax-viewer/?input=K_%7Bn%7D%20%3D%208#2> repeats (half-maximal assembly repeat number, informed by the empirical observation in Mukamel et al. ^12^ that Lp(a) concentrations peak near $n\ \approx\ 8$ in 415,380 UK Biobank participants, rising with KIV-2 repeat number at short isoforms before declining at long isoforms, consistent with a structural threshold below which the kringle scaffold is insufficient for productive apo(a)-LDL assembly), and Hill coefficient
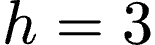
<https://saxarona.github.io/mathjax-viewer/?input=h%20%3D%203#2>, chosen to reproduce the empirical transition and not independently constrained by kinetic data.

#### **S1.8 Secreted Apo(a) Loss and Plasma Clearance**

Secreted apo(a) that does not undergo productive assembly is removed from the secreted pool at the first-order rate
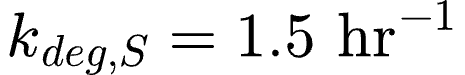
<https://saxarona.github.io/mathjax-viewer/?input=k_%7Bdeg%2CS%7D%20%3D%201.5~%5Ctext%7Bhr%7D%5E%7B-1%7D#2>, calibrated to reproduce the assumed turnover timescale of the extracellular monomeric apo(a) pool^13^. Circulating Lp(a) is cleared at rate:

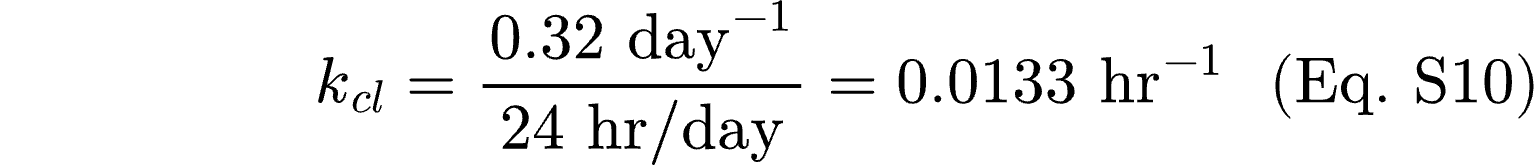
<https://saxarona.github.io/mathjax-viewer/?input=k_%7Bcl%7D%20%3D%20%5Cfrac%7B0.32~%5Ctext%7Bday%7D%5E%7B-1%7D%7D%7B24~%5Ctext%7Bhr%2Fday%7D%7D%20%3D%200.0133~%5Ctext%7Bhr%7D%5E%7B-1%7D%20%5Ctag%7BEq.%20S10%7D#0>

obtained from the fractional catabolic rate reported by Rader 1994 ^3^. Because no statistically significant difference in fractional catabolic rate was observed across isoforms in that study,
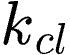
<https://saxarona.github.io/mathjax-viewer/?input=k_%7Bcl%7D#2> is held constant with respect to
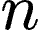
<https://saxarona.github.io/mathjax-viewer/?input=n#2>.

### **S2. Bayesian Parameter Estimation**

#### **S2.1 Rationale for Inference Targets**

The model contains 14 parameters (Table 1 of main text). Of these, eight can be fixed from published biochemical measurements or calibrated to well-characterized kinetic behavior. The four isoform-specific production-rate observations reported by Rader 1994 ^3^ are insufficient to independently identify all remaining parameters; we therefore estimate only the two parameters most directly associated with the poorly characterized relationship between isoform length, ER processing efficiency, and ERAD:
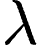
<https://saxarona.github.io/mathjax-viewer/?input=%5Clambda#2> and
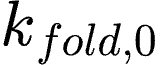
<https://saxarona.github.io/mathjax-viewer/?input=k_%7Bfold%2C0%7D#2>.

#### **S2.2 Prior Distributions**

Weakly informative truncated-normal priors were specified:

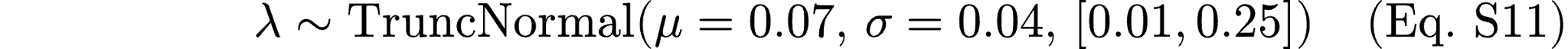
<https://saxarona.github.io/mathjax-viewer/?input=%5Clambda%20%5Csim%20%5Ctext%7BTruncNormal%7D(%5Cmu%3D0.07%2C%5C%2C%20%5Csigma%3D0.04%2C%5C%2C%20%5B0.01%2C%200.25%5D)%20%5Ctag%7BEq.%20S11%7D#0>

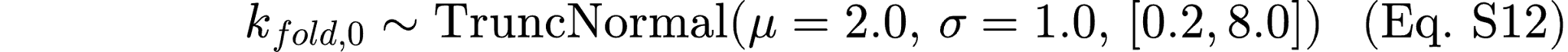
<https://saxarona.github.io/mathjax-viewer/?input=k_%7Bfold%2C0%7D%20%5Csim%20%5Ctext%7BTruncNormal%7D(%5Cmu%3D2.0%2C%5C%2C%20%5Csigma%3D1.0%2C%5C%2C%20%5B0.2%2C%208.0%5D)%20%5Ctag%7BEq.%20S12%7D#0>

The prior center for
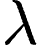
<https://saxarona.github.io/mathjax-viewer/?input=%5Clambda#2> corresponds to an approximately 7% multiplicative increase in ERAD rate per additional KIV-2 repeat, while the prior center for
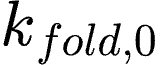
<https://saxarona.github.io/mathjax-viewer/?input=k_%7Bfold%2C0%7D#2> yields the ER residence timescale described in Section S1.5. Lower bounds enforce positive kinetic rates; upper bounds prevent sampling from biologically implausible regions that are not constrained by the available data.

#### **S2.3 Likelihood**

Rader 1994 ^3^ reported apo(a) production rates for four isoforms corresponding approximately to
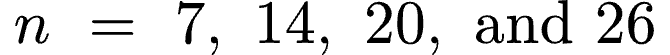
<https://saxarona.github.io/mathjax-viewer/?input=n%5C%20%3D%5C%207%2C%5C%2014%2C%5C%2020%2C%5C%20%5Ctext%7Band%7D%5C%2026#2>. To remove dependence on absolute scaling, observed and predicted production rates were normalized to the
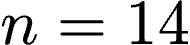
<https://saxarona.github.io/mathjax-viewer/?input=n%20%3D%2014#2> reference isoform:

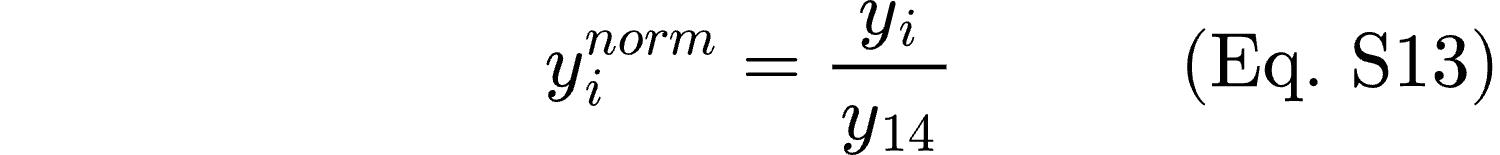
<https://saxarona.github.io/mathjax-viewer/?input=%20y_i%5E%7Bnorm%7D%20%3D%20%5Cfrac%7By_i%7D%7By_%7B14%7D%7D%20%5Ctag%7BEq.%20S13%7D#0>

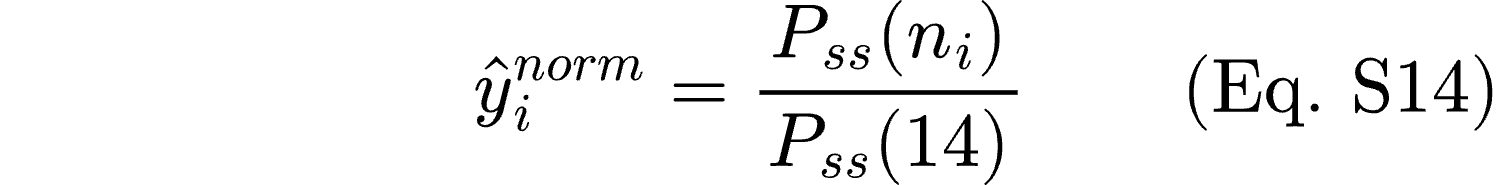
<https://saxarona.github.io/mathjax-viewer/?input=%5Chat%7By%7D_i%5E%7Bnorm%7D%20%3D%20%5Cfrac%7BP_%7Bss%7D(n_i)%7D%7BP_%7Bss%7D(14)%7D%20%5Ctag%7BEq.%20S14%7D#0>

A Gaussian likelihood was assumed:

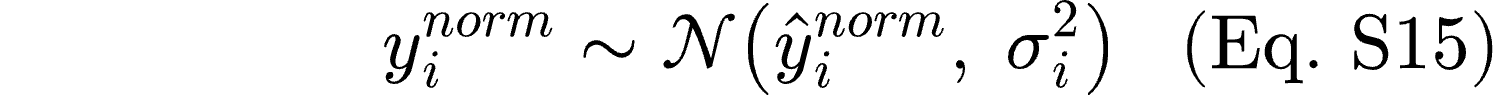
<https://saxarona.github.io/mathjax-viewer/?input=y_i%5E%7Bnorm%7D%20%5Csim%20%5Cmathcal%7BN%7D%5C!%5Cleft(%5Chat%7By%7D_i%5E%7Bnorm%7D%2C%5C%3B%20%5Csigma_i%5E2%5Cright)%20%5Ctag%7BEq.%20S15%7D#0>

where
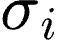
<https://saxarona.github.io/mathjax-viewer/?input=%5Csigma_i#2> is the measurement uncertainty for observation
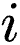
<https://saxarona.github.io/mathjax-viewer/?input=i#2>, approximated from the standard errors digitized from Rader 1994 ^3^. Because inference is conditioned on the closed-form steady-state solution
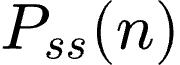
<https://saxarona.github.io/mathjax-viewer/?input=P_%7Bss%7D(n)#2> (Equation 10 of the main text), numerical integration of the ODE system is not required for posterior sampling.

#### **S2.4 Posterior Sampling and Convergence**

Posterior sampling was performed with the No-U-Turn Sampler (NUTS) ^14^ implemented in PyMC v5 ^15^ . Four independent chains were run with 1,000 tuning iterations followed by 2,000 posterior draws per chain (8,000 total draws). A target acceptance probability of 0.92 was used. The PyMC model was specified symbolically using PyTensor ^16^ tensor operations to permit gradient-based sampling through the closed-form of
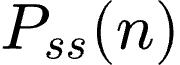
<https://saxarona.github.io/mathjax-viewer/?input=P_%7Bss%7D(n)#2>.

Convergence was assessed using the Gelman–Rubin statistic (
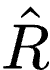
<https://saxarona.github.io/mathjax-viewer/?input=%5Chat%7BR%7D#2>) ^17^ and effective sample size diagnostics computed with ArviZ ^18^. Values of
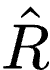
<https://saxarona.github.io/mathjax-viewer/?input=%5Chat%7BR%7D#2> < 1.01 for all parameters were considered indicative of satisfactory convergence. Posterior predictive credible envelopes were generated by evaluating the normalized steady-state model at 500 parameter draws sampled without replacement from the flattened four-chain posterior.

### **S3. Steady-State Analysis**

#### **S3.1 Derivation**

Setting all time derivatives to zero yields closed-form steady-state (ss) expressions. From Equation 1 of the main text:

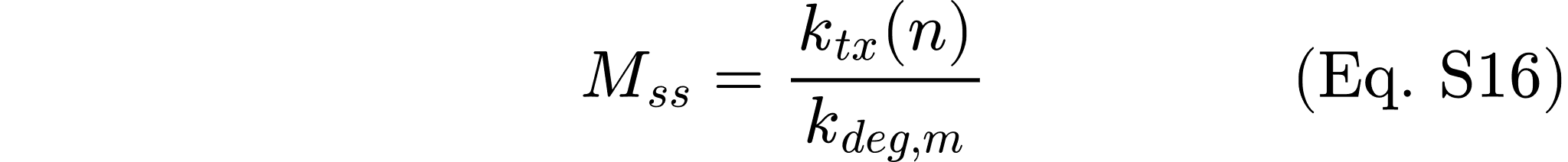
<https://saxarona.github.io/mathjax-viewer/?input=M_%7Bss%7D%20%3D%20%5Cfrac%7Bk_%7Btx%7D(n)%7D%7Bk_%7Bdeg%2Cm%7D%7D%20%5Ctag%7BEq.%20S16%7D#0>

Substituting into Equation 2:

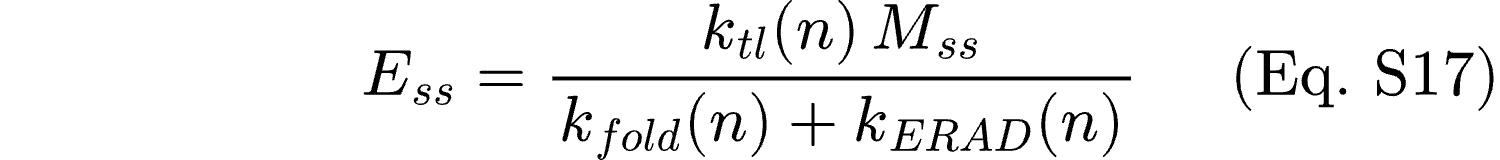
<https://saxarona.github.io/mathjax-viewer/?input=E_%7Bss%7D%20%3D%20%5Cfrac%7Bk_%7Btl%7D(n)%5C%2C%20M_%7Bss%7D%7D%7Bk_%7Bfold%7D(n)%20%2B%20k_%7BERAD%7D(n)%7D%20%5Ctag%7BEq.%20S17%7D#0>

The secreted-pool steady state is:

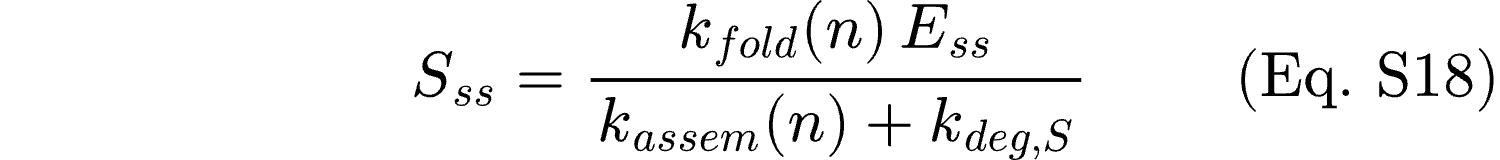
<https://saxarona.github.io/mathjax-viewer/?input=S_%7Bss%7D%20%3D%20%5Cfrac%7Bk_%7Bfold%7D(n)%5C%2C%20E_%7Bss%7D%7D%7Bk_%7Bassem%7D(n)%20%2B%20k_%7Bdeg%2CS%7D%7D%20%5Ctag%7BEq.%20S18%7D#0>

And circulating Lp(a):

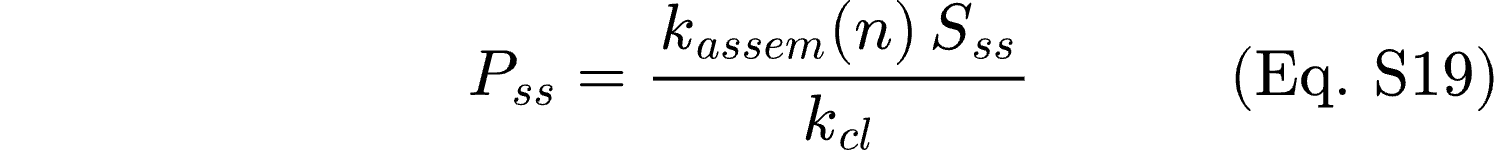
<https://saxarona.github.io/mathjax-viewer/?input=P_%7Bss%7D%20%3D%20%5Cfrac%7Bk_%7Bassem%7D(n)%5C%2C%20S_%7Bss%7D%7D%7Bk_%7Bcl%7D%7D%20%5Ctag%7BEq.%20S19%7D#0>

Substituting Equations S16–S18 into S19 gives the compact expression:

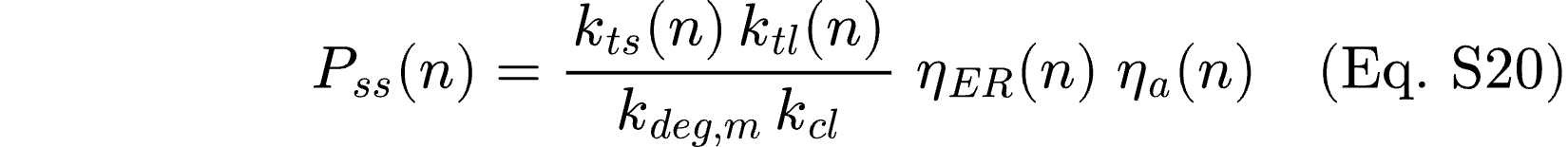
<https://saxarona.github.io/mathjax-viewer/?input=P_%7Bss%7D(n)%20%3D%20%5Cfrac%7Bk_%7Bts%7D(n)%5C%2C%20k_%7Btl%7D(n)%7D%7Bk_%7Bdeg%2Cm%7D%5C%2C%20k_%7Bcl%7D%7D%5C%3B%20%5Ceta_%7BER%7D(n)%5C%3B%20%5Ceta_a(n)%20%5Ctag%7BEq.%20S20%7D#0>

where ER processing efficiency
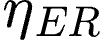
<https://saxarona.github.io/mathjax-viewer/?input=%5Ceta_%7BER%7D#2> and assembly efficiency
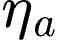
<https://saxarona.github.io/mathjax-viewer/?input=%5Ceta_%7Ba%7D#2> are defined, respectively, as:

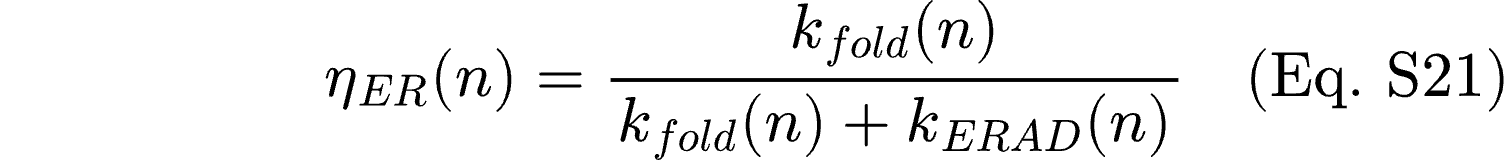
<https://saxarona.github.io/mathjax-viewer/?input=%5Ceta_%7BER%7D(n)%20%3D%20%5Cfrac%7Bk_%7Bfold%7D(n)%7D%7Bk_%7Bfold%7D(n)%20%2B%20k_%7BERAD%7D(n)%7D%20%5Ctag%7BEq.%20S21%7D#0>

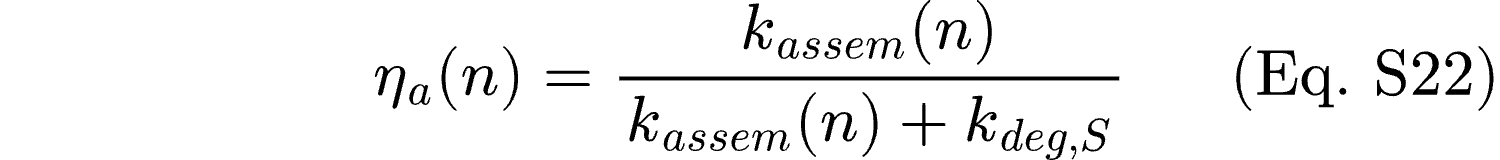
<https://saxarona.github.io/mathjax-viewer/?input=%5Ceta_a(n)%20%3D%20%5Cfrac%7Bk_%7Bassem%7D(n)%7D%7Bk_%7Bassem%7D(n)%20%2B%20k_%7Bdeg%2CS%7D%7D%20%5Ctag%7BEq.%20S22%7D#0>

This factored form separates the contributions of transcription/translation, ER quality control, assembly, and clearance, enabling each component to be analyzed independently.

#### **S3.2 Normalization Convention**

Because the experimental production rates of Rader 1994 ^3^ are expressed relative to the
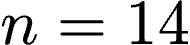
<https://saxarona.github.io/mathjax-viewer/?input=n%20%3D%2014#2> isoform, model predictions were normalized accordingly:

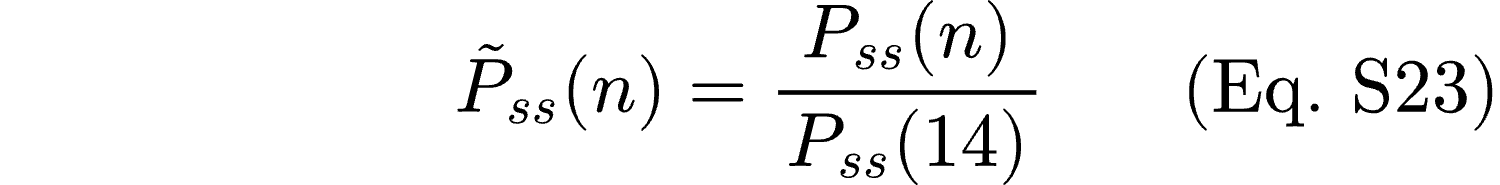
<https://saxarona.github.io/mathjax-viewer/?input=%5Ctilde%7BP%7D_%7Bss%7D(n)%20%3D%20%5Cfrac%7BP_%7Bss%7D(n)%7D%7BP_%7Bss%7D(14)%7D%20%5Ctag%7BEq.%20S23%7D#0>

This normalization eliminates the absolute scaling of
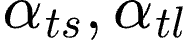
<https://saxarona.github.io/mathjax-viewer/?input=%5Calpha_%7Bts%7D%2C%20%5Calpha_%7Btl%7D#2>, and other global throughput parameters, focusing inference on the relative isoform-length dependence of apo(a) production.

### **S4. Goodness-of-Fit Assessment**

Agreement between model predictions and the four Rader 1994 ^3^ production-rate observations was quantified using the chi-squared statistic ^19^:

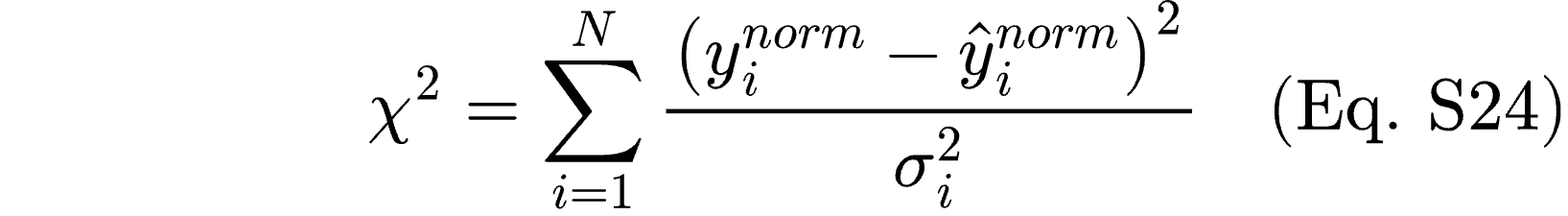
<https://saxarona.github.io/mathjax-viewer/?input=%5Cchi%5E2%20%3D%20%5Csum_%7Bi%3D1%7D%5E%7BN%7D%20%5Cfrac%7B%5Cleft(y_i%5E%7Bnorm%7D%20-%20%5Chat%7By%7D_i%5E%7Bnorm%7D%5Cright)%5E2%7D%7B%5Csigma_i%5E2%7D%20%5Ctag%7BEq.%20S24%7D#0>

where
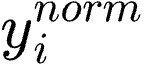
<https://saxarona.github.io/mathjax-viewer/?input=y_i%5E%7Bnorm%7D#2> and
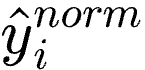
<https://saxarona.github.io/mathjax-viewer/?input=%5Chat%7By%7D_i%5E%7Bnorm%7D#2> are the normalized observed and predicted production rates (Section S2.3), respectively, and
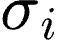
<https://saxarona.github.io/mathjax-viewer/?input=%5Csigma_i#2> is the measurement uncertainty. With
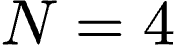
<https://saxarona.github.io/mathjax-viewer/?input=N%20%3D%204#2> observations and one degree of freedom consumed by the normalization constraint, the effective degrees of freedom are
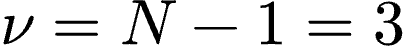
<https://saxarona.github.io/mathjax-viewer/?input=%5Cnu%20%3D%20N%20-%201%20%3D%203#2>. A p-value was obtained from the upper tail of the
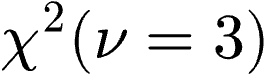
<https://saxarona.github.io/mathjax-viewer/?input=%5Cchi%5E2(%5Cnu%20%3D%203)#2> distribution.

### **S5. Sensitivity Analysis**

To identify which parameters most strongly regulate each model output, normalized local sensitivity coefficients were computed for all 13 model parameters across the full physiological KIV-2 range
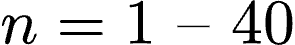
<https://saxarona.github.io/mathjax-viewer/?input=n%20%3D%201%5C%20%E2%80%93%5C%2040#2>. For an output
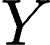
<https://saxarona.github.io/mathjax-viewer/?input=Y#2> and parameter
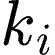
<https://saxarona.github.io/mathjax-viewer/?input=k_i#2>, the normalized sensitivity coefficient is:

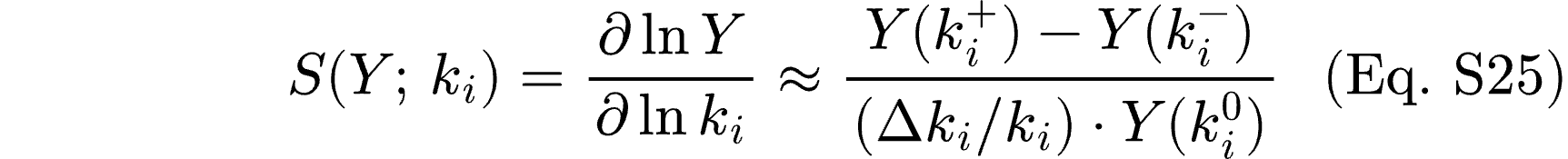
<https://saxarona.github.io/mathjax-viewer/?input=S(Y%3B%5C%2C%20k_i)%20%3D%20%5Cfrac%7B%5Cpartial%20%5Cln%20Y%7D%7B%5Cpartial%20%5Cln%20k_i%7D%20%5Capprox%20%5Cfrac%7BY(k_i%5E%2B)%20-%20Y(k_i%5E-)%7D%7B(%5CDelta%20k_i%20%2F%20k_i)%20%5Ccdot%20Y(k_i%5E0)%7D%5Ctag%7BEq.%20S25%7D#0>

which equals the fractional change in
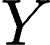
<https://saxarona.github.io/mathjax-viewer/?input=Y#2> per unit fractional change in
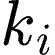
<https://saxarona.github.io/mathjax-viewer/?input=k_i#2> at the local operating point.

### **S6. Computational Implementation**

All analyses were implemented in Python. The ODE system was integrated using `scipy.integrate.solve_ivp` (SciPy ^20^) with the adaptive Dormand–Prince RK45 solver; closed-form steady-state solutions were evaluated directly in NumPy ^21^ without numerical integration wherever possible.

Bayesian inference was implemented in PyMC v5 ^15^ with PyTensor ^16^ for automatic differentiation and gradient computation. Convergence was assessed via $\hat{r}$ and effective sample size diagnostics using ArviZ ^18^. Prior predictive samples for marginal distribution visualization were drawn from truncated normal distributions using `scipy.stats.truncnorm`.

Local sensitivity matrices (shape 13 × 40) were computed using NumPy ^21^. Figures were generated with Matplotlib ^22^ using the ggplot style with custom settings; heatmaps used a diverging colormap constructed via `LinearSegmentedColormap`. All figures were exported at 300 DPI with transparent backgrounds.

#### **S6.1 Data and Code Availability**

All data and code are available on GitHub at the repository accompanying this work [Lp(a)_ODE](https://github.com/caterer-z-t/Lp-a-_ODE).

### **S.REFERENCES**
